# NEBULA: navigating protein embedding space across the Eukaryote Tree of Life

**DOI:** 10.64898/2026.12.14.774072

**Authors:** Belén Carbonetto, Daniela Burnes, Hafssa El Hany Milada, Martín-Agirre Íñigo de, Emma Rión, Ana Rojas, Aureliano Bombarely, Rosa Fernández

**Author notes:** contributed equally (Daniela Burnes, Hafssa El Hany Milada).

## Abstract

Protein language models (pLMs) encode sequences as high-dimensional embeddings that capture molecular similarities beyond those detected by sequence alignment, offering a complementary perspective on protein evolution. Yet the evolutionary organization of embedding space remains poorly understood, and tools to navigate it at scale are limited. Here, we introduce NEBULA (Nearest-neighbour Embedding-Based search in protein space for Ultra-LArge datasets), a BLAST-like framework for exact nearest-neighbour searches across approximately 139 million protein embeddings from 6,063 organisms spanning animals, plants, fungi, protists and Asgard archaea, inferred with ProtT5. In a benchmark of 5,028 animal orthogroups, NEBULA achieved 92.1% mean precision among the ten highest-ranked hits, compared with 96.1% for DIAMOND, although DIAMOND performed better over complete retrieval lists. Among sequence-divergent proteins, NEBULA recovered more than twice as many same-fold hits below 20% sequence identity as DIAMOND searches. Analyses of intrinsically disordered and putative orphan proteins further revealed molecular neighbourhoods that conventional sequence- and structure-based approaches may struggle to characterize. By searching embeddings directly, NEBULA complements sequence alignment when detectable similarity is weak, without requiring experimentally determined or predicted structures for queries. NEBULA combines broad taxonomic representation with efficient searches and functional metadata, making poorly characterized regions of protein space accessible for comparative investigation and establishes a foundation for exploring how evolutionary history, molecular constraints and functional diversification shape the organization of protein embedding space across the Eukaryote Tree of Life.

## INTRODUCTION

Understanding how proteins evolve across the tree of life is central to comparative genomics and molecular evolution. Traditionally, the evolutionary history of genes and gene families has been reconstructed through sequence comparisons, which provide the basis for identifying homologues, inferring phylogenetic relationships and investigating changes in molecular function. Alignment-based methods such as BLAST (Altschul et al., 1990) and DIAMOND (Buchfink et al., 2021) have become indispensable for these purposes, allowing researchers to explore increasingly large protein sequence databases. However, as sequences diverge over evolutionary time, their similarities become progressively more difficult to detect, particularly for rapidly evolving or deeply divergent proteins. Moreover, sequence divergence does not necessarily translate into equivalent changes in protein structure or function, as proteins can retain similar molecular properties despite substantial sequence differentiation. Consequently, conventional sequence comparisons provide an essential, but incomplete, perspective on the evolutionary relationships and functional diversification of proteins.

Protein language models (pLMs) are opening new possibilities for investigating molecular evolution from a complementary perspective. Trained on large collections of protein sequences, these models encode proteins as high-dimensional numerical representations, or embeddings, that capture statistical regularities associated with sequence, structure and function (Elnaggar et al., 2022). Rather than comparing proteins exclusively through residue-level alignments, embeddings make it possible to investigate their relationships through distances in a shared multidimensional space. This representation has already demonstrated considerable potential for detecting distant protein similarities, predicting molecular functions and exploring evolutionary relationships that may be difficult to recover using conventional approaches (Hie et al., 2022; Liu et al., 2024; Martínez-Redondo et al., 2025; Pérez-Canales et al., 2026). More broadly, embedding-based representations offer the possibility of investigating molecular evolution through the geometry of protein space, providing new perspectives on homology, divergence and convergence that complement traditional sequence-based approaches (Fernández et al., 2026).

Despite these advances, the evolutionary organization of protein embedding space remains poorly understood, particularly across the enormous phylogenetic diversity of the tree of life. Although recent studies have shown that embeddings retain aspects of phylogenetic information (Tule et al., 2025), the extent to which distances in this space reflect common ancestry, structural conservation, functional divergence or other molecular properties remains unresolved. Moving towards an evolutionary interpretation of protein embedding space requires investigating how molecular divergence and evolutionary history are represented in its underlying geometry (Fernández et al. 2026). Addressing these questions requires moving beyond individual proteins or selected gene families towards a broader characterization of the protein embedding landscape, in which molecular relationships can be investigated across hundreds or thousands of species. Such an approach could reveal previously unexplored patterns of protein diversification and provide a complementary framework for studying how gene families evolve over time.

A major limitation, however, is that the ability to generate large collections of protein embeddings has advanced more rapidly than our capacity to explore them systematically. Several approaches have demonstrated the potential of embeddings for protein retrieval, including PLMSearch (Liu et al., 2024), pLM-BLAST (Kaminski et al., 2023) and NEAR (Olson et al., 2025), while embedding-based functional annotation frameworks such as FANTASIA (Pérez-Canales et al., 2026) have extended their application to large-scale comparative genomics and the functional characterization of proteins from non-model organisms (Martínez-Redondo et al., 2025). More recently, the FANTASIA suite has provided a reproducible and configurable framework for functional annotation transfer using multiple pLMs, further demonstrating the potential of embedding similarities for extracting biologically meaningful information from protein sequences (Pérez-Canales et al., 2026). Nevertheless, functional annotation and the systematic exploration of evolutionary relationships in embedding space represent distinct, albeit complementary, objectives. The routine exploration of protein embedding space remains challenging, particularly when considering datasets comprising tens of millions of proteins distributed across deeply divergent taxa. Precomputed embeddings are often generated for specific applications, and their broader reuse requires computational infrastructure for storing, indexing and searching high-dimensional vectors. Furthermore, interpreting embedding similarities requires linking retrieved proteins to their taxonomic origins, functional annotations and sequence-based relationships. Thus, beyond the development of new models and annotation methods, there is a need for accessible, taxonomically comprehensive reference resources that allow researchers to navigate protein embedding space in a systematic, reproducible and computationally efficient manner.

Here, we introduce NEBULA (Nearest-neighbour Embedding-Based search in protein space for Ultra-LArge datasets), a search framework designed to facilitate the exploration of protein embedding space across the tree of life. NEBULA combines an extensive reference database of approximately 139 million protein embeddings from 6,068 species, spanning animals, plants, fungi, other eukaryotes and Asgard archaea, with a nearest-neighbour search engine based on exact cosine similarity. Conceptually analogous to BLAST for protein sequences, NEBULA enables users to query the embedding space using protein sequences or precomputed embedding representations, retrieve their closest neighbours and investigate their taxonomic and functional distributions. To establish its performance and biological interpretability, we systematically compare NEBULA with DIAMOND using more than 5,000 animal orthogroups, examine its behaviour in conserved and putatively orphan proteins, and evaluate its ability to retrieve structurally related proteins beyond the limits of conventional sequence similarity. Rather than replacing alignment-based methods, NEBULA provides an additional entry point into protein diversity, making large-scale embedding comparisons accessible for comparative genomics and molecular evolution. By enabling researchers to navigate the molecular neighbourhoods occupied by proteins across the tree of life, NEBULA transforms protein embedding space into an explorable evolutionary landscape, opening new avenues to uncover hidden molecular relationships, trace the diversification of gene families, and investigate the emergence of protein innovations across deep evolutionary time.

## MATERIALS AND METHODS

### NEBULA search engine and reference databases

NEBULA’s pipeline searches a query against a reference database in six steps (Fig. 1). The query is a protein FASTA file (2) Embedding. Sequences are sorted by length and embedded with ProtT5-XL-UniRef50 (Elnaggar et al., 2022) (half precision on a GPU (16-bit), float32 on a CPU) as in the FANTASIA-Lite implementation (Pérez-Canales et al., 2026). The residue-level representations of the encoder are averaged over all positions, to give one 1,024-dimensional vector per protein (3) Normalisation. Each vector is L2-normalised and because these embeddings have unit length, the inner product between two vectors is their cosine similarity. (4) Filtering (optional). A metadata expression selects the eligible reference proteins. (5) Exact search. Each dataset is searched in turn with a flat FAISS inner-product index, which returns the *k* nearest vectors per query, where k is the number of hits requested by the user. (6) Ranking and output. The hits of all datasets are merged, ranked again by cosine similarity, and the best k per query are joined to the metadata (row i of the table describes vector i of the index) and written as a table with columns: *rank, cosine similarity, identifiers, taxonomy, protein length, GO terms*.

**Figure 1.**
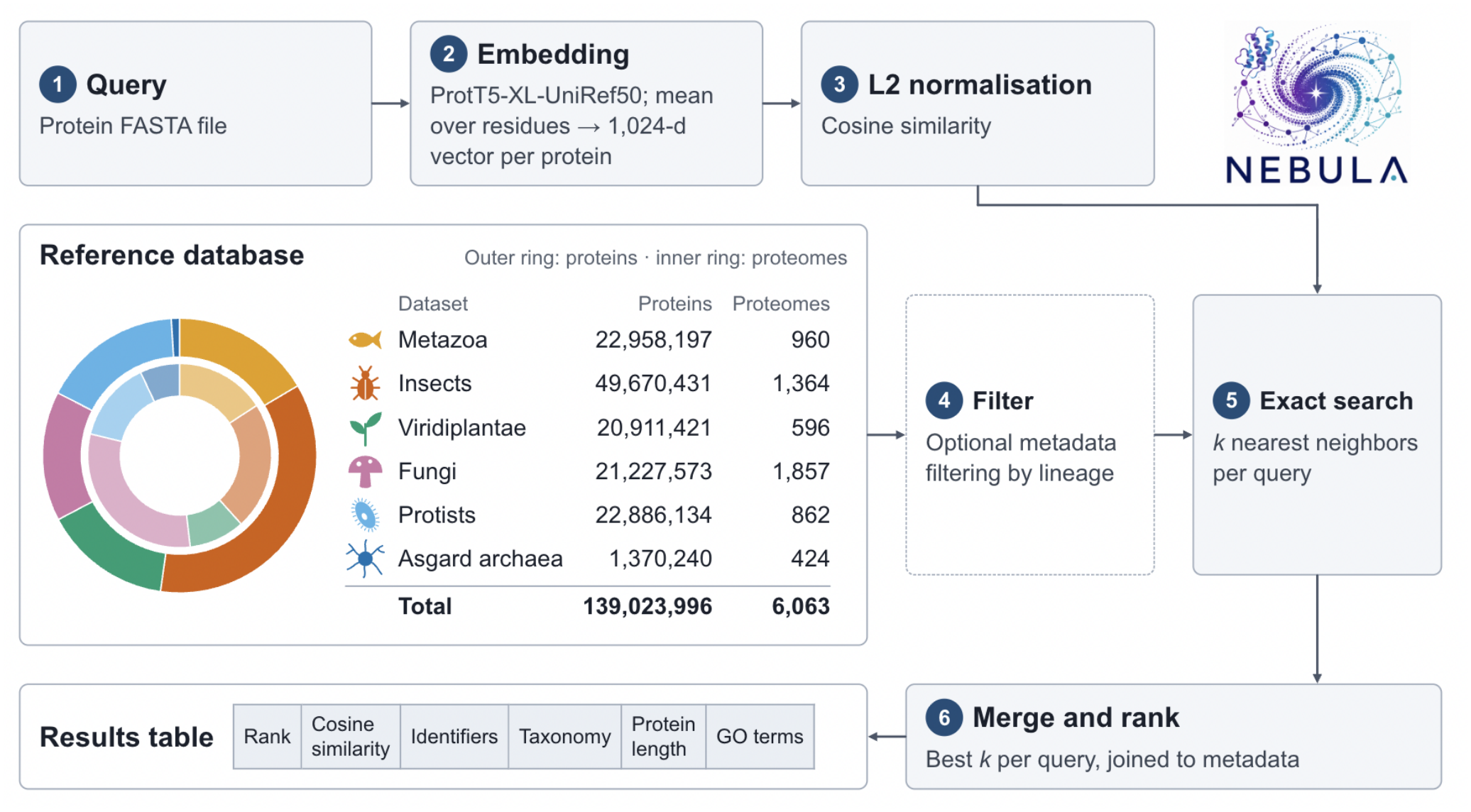
NEBULA search pipeline. A query protein FASTA file is embedded with ProtT5-XL-UniRef50 and L2-normalised, so that the inner product equals the cosine similarity (steps 1–3). An optional metadata expression selects the eligible reference proteins (step 4), and each dataset of the reference database is searched in turn with an exact, flat FAISS inner-product index, which returns the k nearest vectors per query (step 5). The hits of all datasets are merged, ranked by cosine similarity, and the best k per query are joined to the metadata and written as a results table (step 6).

The reference embeddings were produced with the FANTASIA v1 pipeline (Martínez-Redondo et al., 2025) using the same model. In short, for each proteome, identical sequences were first collapsed with CD-HIT 4.8.1 (Fu et al. 2012) at 100% identity, and proteins longer than 5,000 amino acids were removed (which represent 0.023% of the total number of proteins). Embeddings were then computed with bio-embeddings 0.2.2 (Dallago et al., 2021) using the prottrans_t5_xl_u50 protocol, which runs the encoder of ProtT5-XL-UniRef50 (Elnaggar et al., 2022) with the model weights in half-precision (16-bit). Each protein is represented by one 1,024-dimensional vector, the mean of the residue-level representations. The embeddings were stored as one HDF5 file per proteome, with the protein identifier stored as an attribute, and were imported into NEBULA. Each reference dataset was stored as an exact (flat) FAISS inner-product index (Johnson et al., 2021) and a metadata table in Parquet format, in which row *i* describes vector *i* of the index.

NEBULA collection of reference databases was built to span the eukaryote tree of life with Asgard archaea, the closest known prokaryotic relatives of eukaryotes, as an outgroup. It comprises 139,023,996 protein embeddings from 6,063 proteomes in five groups. Four are eukaryote groups (137,653,756 proteins from 5,639 proteomes): (1) animals, with the broad *metazoa* dataset (22,958,197 proteins from 960 proteomes) and the *insects* dataset (49,670,431 proteins from 1,364 proteomes); (2) green plants and algae, the *viridiplantae* dataset (20,911,421 proteins from 596 proteomes); (3) *fungi* (21,227,573 proteins from 1,857 proteomes); and (4) *protists* (22,886,134 proteins from 862 proteomes). The fifth group (5) is the *Asgard* archaea (1,370,240 proteins from 424 proteomes). Most proteomes were obtained from previously curated databases; metazoa proteomes were retrieved from MATEdb2 database (Martinez-Redondo et. al 2024); protists from EukProt database (Richter, Daniel J et al 2022); insects from InsectBase 3.0 (Wang et al., 2026) and green plants, algae and fungi proteomes were retrieved from NCBI, only reference genomes with available annotations (up to April 2026) were used and protein sequence files were obtained using *gffread* (Pertea & Pertea, 2020) on each reference assembly .fasta and .gff files. Asgard archaea proteomes were retrieved from Feng et al (2025). The full set of NEBULA reference databases comprises a total of 6,054 source organisms (Supplementary Table 1). The GOA_uniprot_2025 (the Uniprot Consortium 2025) database was also included, with 121,477 UniProt proteins with experimentally supported GO annotations. This database was used to assign the GO terms included in the metadata for each proteome, and predictions were done with FANTASIA v1, with transference of GO terms from the closest neighbour (k=1) based on cosine distance.

### Time performance and requirements

We timed NEBULA and DIAMOND on one multi-user server (AMD Threadripper PRO 5995WX, 64 cores/128 threads, 503 GB RAM, NVIDIA RTX A2000 12 GB) under concurrent load (1-minute load average 42–71, against 128 hardware threads), limiting both tools to 32 threads. Queries were 1, 10, 100 and 1,000 proteins of the human proteome in NEBULA (*HSAP1*, 20,522 proteins predicted from the CHM13v2 genome assembly) and searched against the metazoa database. We timed separately (i) the embedding step on the GPU (1, 10, 100 and 1,000 queries) and on the CPU (1, 10 and 100 queries), (ii) the exact search with the index already in memory, for k = 10, 100 and 1,000, (iii) loading of the index from a cold and from a warm file cache, and (iv) the complete command (FASTA in, hit table out, k = 100). NEBULA reads each index into memory, so loading the index is the main fixed cost of a search. The datasets are searched one after another in NEBULA. All timings were measured against the metazoa dataset (22,958,197 proteins; index 94.0 GB, metadata 1.9 GB), so a single index was held in memory. Measurements of (i) and (ii) were repeated three times (once for 1,000 queries), and each complete command was run once. For the GPU embedding of the 1,000 queries, the six sequences longer than 3,000 amino acids were truncated to 3,000 (0.8% of the residues) because they exceeded the GPU memory size.

For a search on the complete collection, the indexes are read in turn, so memory use is set by the largest index selected, while the load time adds up across datasets (not measured).

NEBULA requires Python 3.11.15, PyTorch 2.12.1, transformers 5.12.1, FAISS 1.13.2, NumPy 2.4.6, pandas 3.0.3 and PyArrow 24.0.0.

### Benchmarking NEBULA against sequence-based searches

To evaluate the performance of NEBULA and determine under which conditions embedding-based searches provide complementary information to conventional sequence comparisons, we designed a series of benchmarks addressing different aspects of protein similarity. We first assessed the recovery of evolutionarily related proteins using previously inferred animal orthogroups, followed by a focused analysis of conserved single-copy genes. We then investigated whether intrinsic disorder influenced the relative performance of embedding- and sequence-based searches. Finally, we examined two particularly challenging cases: putative orphan proteins without detectable sequence homologues, and structurally similar proteins with extensive sequence divergence.

#### Retrieval performance across animal orthogroups

To systematically assess NEBULA’s ability to retrieve evolutionarily related proteins, we used orthogroups previously inferred from the metazoan dataset (Martínez-Redondo, Eleftheriadi et al., 2026). We selected orthogroups containing between 100 and 5,000 proteins and exactly one human representative. These criteria ensured a sufficiently large number of related proteins for evaluating retrieval performance while providing a single query per orthogroup. The resulting dataset comprised 5,028 orthogroups, each represented by its human protein, which was queried against the metazoan reference database. Retrieval performance was evaluated according to whether the identified proteins belonged to the same orthogroup as the query, providing a consistent reference for comparing embedding- and sequence-based searches.

To account for differences in orthogroup size and evaluate retrieval at comparable depths relative to the number of expected members, orthogroups were divided into four size classes: 100-499 proteins (841 orthogroups), 500-999 (1,441), 1,000-1,999 (2,547) and 2,000-4,873 (199). NEBULA searches were performed with a maximum of 600, 1,200, 2,400 and 6,000 hits per query, respectively. The same queries were searched with DIAMOND v2.1.9 (Buchfink et al., 2021), using the --more-sensitive mode, an E-value threshold of 10⁻³ and the same maximum number of hits for each size class. Both approaches were evaluated against the same reference proteins, with NEBULA hits ranked by cosine similarity and DIAMOND hits by bit score. Self-hits, which occupied the first position in both searches, were excluded from subsequent analyses.

We evaluated retrieval performance using average precision (AP), which accounts for both the proportion of orthogroup members recovered and their positions within the ranked list. For each query, AP was calculated as the sum of precision values at the ranks where members of the query orthogroup were retrieved, divided by the total number of other members of that orthogroup present in the reference database. We additionally calculated precision among the first 10, 50, 100 and 599 non-self hits to examine how retrieval accuracy changed with search depth. NEBULA returns a fixed number of nearest neighbours ranked by embedding similarity, whereas DIAMOND’s lists end when hits are no longer significant. We therefore used precision among the first hits to assess the reliability of the nearest neighbours and AP to assess the recovery of the protein families.

To assess the biological interpretability of embedding similarity scores, we also examined how retrieval precision varied across different cosine similarity intervals (≥0.95, 0.90–0.95, 0.85– 0.90, 0.80–0.85 and <0.80). For comparison, DIAMOND hits were grouped according to their sequence identity (Table 1). We then investigated the characteristics of orthogroups for which NEBULA performed better than DIAMOND. Each orthogroup was classified according to the search method achieving the highest AP, and differences in orthogroup size and query length were examined between the two groups. To determine whether these characteristics were associated with the magnitude of NEBULA’s retrieval performance, we further divided NEBULA-winning orthogroups into three AP classes (<0.4, 0.4–0.6 and 0.6–1.0).

**Table 1.** Precision of the first ten hits of each query, by NEBULA cosine similarity band and, for comparison, by DIAMOND alignment identity band. 5,028 orthogroup queries; a hit is a true positive if it belongs to the query’s orthogroup.

| **NEBULA cosine band** | **Hits** | **Precision (%)** | **DIAMOND identity band** | **Hits** | **Precision (%)** |
|---|---|---|---|---|---|
| 0.95–1.00 | 40,951 | 96.8 | 90–100% | 10,963 | 96.7 |
| 0.90–0.95 | 5,723 | 85.0 | 70–90% | 22,696 | 97.1 |
| 0.85–0.90 | 2,235 | 57.8 | 50–70% | 12,960 | 95.6 |
| 0.80–0.85 | 1,059 | 43.1 | 30–50% | 3,521 | 91.1 |
| < 0.80 | 312 | 22.4 | < 30% | 108 | 75.0 |
| All hits | 50,280 | 92.1 | All hits | 50,248 | 96.1 |

#### Retrieval of conserved single-copy genes

To investigate the performance of NEBULA under conditions in which sequence-based methods are expected to recover evolutionary relationships reliably, we performed a separate analysis of highly conserved single-copy genes. These genes provide a useful benchmark because their generally conserved sequences and relatively simple duplication histories facilitate the identification of corresponding family members across species.

We identified conserved single-copy genes using BUSCO v5.7.1 (Manni et al., 2021), run in protein mode on the human proteome included in NEBULA (HSAP1), with the metazoa_odb10 reference dataset comprising 954 BUSCO groups. Of the 916 complete single-copy genes identified, 782 were represented among the 5,028 queries of the systematic orthogroup benchmark. We compared NEBULA and DIAMOND for these 782 genes using the same searches and orthogroup assignments described above. Retrieval performance was evaluated using AP, precision among the first ten non-self hits, and recall at *k* = *R*, where *R* represents the number of other members of the corresponding orthogroup present in the reference database and retrievable by both methods (median *R* = 1,018). Recall was calculated as the proportion of these members recovered among the first *R* hits. Where DIAMOND returned fewer than *R* hits, its recall was calculated using the complete list of reported hits.

To illustrate how retrieval performance varied among conserved genes and across increasing search depths, we selected six representative BUSCO genes whose orthogroups contained between 900 and 1,500 retrievable members. These were chosen according to their NEBULA AP values, selecting the genes closest to the 10th, 25th, 50th, 75th and 90th percentiles, together with one gene in the upper 1% (98.8th percentile). For each gene, we calculated precision and recall at *k* = 100, 250, 500, 1,000 and 1,500. Gene names correspond to the descriptions of their BUSCO reference groups in OrthoDB, with group identifiers associated with the metazoan taxon (NCBI taxon ID 33208).

#### Influence of intrinsic disorder on retrieval performance

Because embedding-based similarities may capture molecular properties that are not adequately represented by conventional sequence comparisons, we next investigated whether intrinsic disorder influenced the relative performance of NEBULA and DIAMOND. Intrinsically disordered proteins lack a stable three-dimensional structure over part or all of their sequence, making them particularly relevant for examining the information captured by protein language model representations.

We quantified intrinsic disorder in the 5,028 human query proteins using two complementary approaches. First, we used IDRome (Tesei et al., 2024), which provides annotations of intrinsically disordered regions (IDRs) for 15,424 human proteins based on AlphaFold2 confidence scores and conformational ensemble analyses using CALVADOS2 (Tesei and Lindorff-Larsen, 2023). Queries were matched to IDRome entries through UniProt accessions, resulting in 4,018 mapped proteins. IDRome identifies disordered regions using window-averaged AlphaFold2 pLDDT scores, classifying regions with scores below 0.7 as disordered and above 0.8 as folded, with intermediate regions resolved according to their neighbours. Only regions between 30 and 1,500 residues are retained. For each query, we calculated the fraction of disordered residues as the combined length of its annotated IDRs divided by the protein length, assigning a value of zero to proteins without a corresponding IDR annotation. Proteins were classified as fully disordered according to the IDRome is_idp annotation, which identifies proteins containing a single IDR spanning their entire sequence.

Second, to obtain disorder estimates for all 5,028 queries independently of IDRome coverage, we used metapredict V3 (v3.1.01; Lotthammer et al., 2024). This method assigns a disorder score between 0 and 1 to each residue. Residues with scores above 0.5 were classified as disordered, and proteins were considered fully disordered when more than 80% of their residues met this criterion. We compared the frequency of fully disordered proteins and the distribution of disordered fractions between queries for which NEBULA or DIAMOND achieved higher AP, to determine whether intrinsic disorder was associated with differences in retrieval performance.

#### Exploring the molecular neighbourhoods of putative orphan proteins

We next investigated whether embedding-based searches could reveal informative molecular neighbourhoods for proteins lacking detectable homologues by conventional sequence searches. These proteins represent a particularly challenging case because sequence-based methods provide limited information about their evolutionary relationships, while their molecular characteristics may also constrain structural analyses. Rather than assuming that embedding neighbours represent previously undetected homologues, we examined their similarity, sequence characteristics and taxonomic composition to investigate the properties underlying their organization in embedding space.

Putative orphan proteins were identified from the human proteome included in NEBULA (HSAP1). We initially selected 685 proteins that were not assigned to any metazoan orthogroup and classified as singletons. Among these, 280 had no DIAMOND hits other than themselves when searched against the metazoan reference database (--more-sensitive, E ≤ 10⁻³). We excluded sequences containing internal stop codons (53 proteins) or exceeding 3,000 amino acids (eight proteins), with two proteins satisfying both exclusion criteria. After filtering, the dataset comprised 257 putative orphan proteins and 369 other singletons. All query sequences were embedded and searched against the metazoan reference database using NEBULA with *k* = 500. Self-hits were excluded, and the 100 nearest neighbours of each query were retained for analysis. Retrieved proteins were additionally classified according to whether they were assigned to an orthogroup or represented singletons.

To investigate whether putative orphan proteins differed in their molecular properties from proteins with established orthogroup membership, we predicted intrinsic disorder using metapredict V3, as described above, and compared the proportion of fully disordered proteins and their disordered fractions with those of the 5,028 orthogroup queries.

We then characterized the embedding similarities and sequence properties of their nearest neighbours. As a descriptive reference for the range of cosine similarities expected between orphan queries and randomly sampled database proteins, we generated 100 random sets of 100 proteins from the metazoan database using a fixed random seed. For each orphan and random set, we recorded the tenth-highest cosine similarity and averaged this value across replicates. Because the actual NEBULA searches select nearest neighbours from the entire database of approximately 22.8 million proteins, this comparison was used only to describe similarities relative to random protein samples, rather than as a matched null model for nearest-neighbour retrieval.

To investigate whether orphan neighbourhoods were characterized by particular protein lengths, we compared the length distribution of their 25,700 retrieved hits with those of 100 random samples containing the same number of proteins, drawn either from the complete metazoan reference database or from its singleton proteins. We also examined how frequently individual reference proteins were shared among the nearest-neighbour lists of different orphan queries, allowing us to determine whether the retrieved neighbourhoods were concentrated around a limited number of recurrent proteins or distributed across more diverse regions of embedding space.

We further investigated whether the taxonomic composition of orphan neighbourhoods differed from the representation of taxa in the reference database. For each orphan, we calculated the Bray–Curtis dissimilarity between the phylum composition of its 100 nearest neighbours and that of two reference distributions, the complete metazoan database and its singleton subset. To account for differences in the representation of phyla, we generated expected compositions by multinomial sampling of 100 proteins from each reference distribution, using 100 replicates per orphan. We then calculated the proportion of orphan neighbourhoods whose dissimilarity exceeded the 95th percentile of the corresponding random distributions. Taxonomic compositions were visualized using principal coordinates analysis (PCoA) of Bray–Curtis distances, with 95% ellipses estimated from the covariance of random samples using a chi-square distribution with two degrees of freedom. Differences between orphan neighbourhoods and random reference samples were assessed using PERMANOVA with 999 permutations, while differences in within-group dispersion were evaluated using PERMDISP, also with 999 permutations, across the 100 random replicates.

Finally, to visualize the distribution of orphan proteins and their nearest neighbours relative to other regions of the embedding space, we constructed a joint projection containing the orphan and non-orphan singleton queries, their 100 nearest neighbours, 20,000 randomly sampled metazoan proteins, 20,000 randomly sampled singletons, and the 100 nearest neighbours of each of the six BUSCO genes selected previously. The 1,024-dimensional embeddings were first reduced to 50 dimensions using principal component analysis (scikit-learn v1.9.0) and subsequently projected using UMAP (umap-learn v0.5.12; n_neighbors = 30, min_dist = 0.1, cosine metric, random seed = 42).

### Retrieval of structurally similar proteins beyond sequence similarity

A major challenge in studying protein evolution in non-model organisms is the identification of molecular relationships among poorly characterized proteins, particularly when conventional sequence searches provide limited information. Although protein language models have already demonstrated their ability to recover structural similarities among highly divergent sequences (Heinzinger et al., 2022), we sought to evaluate the potential of NEBULA as a resource for exploring these poorly characterized regions of protein space. To this end, we analyzed the performance on queries with experimentally known structure and extensive sequence divergence with the reference dataset.

Queries were drawn at random from experimentally determined structures. We downloaded the PISCES culled list of 7,787 PDB chains (sequence identity ≤ 25%, X-ray crystallography, resolution ≤ 2.0 Å, R-factor ≤ 0.25, no chain breaks, length 40–10,000 residues) (Wang & Dunbrack 2003). We restricted queries to proteins of 120–350 residues (UniProt canonical length), which corresponds to one or two domains. This limits the number of multi-domain queries, for which a fold-level comparison covers only part of the protein, and keeps the retrieved proteins within the length range that can be folded with ESMFold at reasonable cost. To limit the number of structures to download, we first took the 6,199 chains of 100–450 residues from the PISCES list and put them in random order (seed 2026). We then mapped each chain to UniProt with SIFTS (Dana et al., 2018) (release of 30 November 2026, based on PDB and UniProt release 2026_04) and retained the chains that map to exactly one UniProt accession (5,901 chains). Among these, we kept those with a UniProt canonical sequence of 120–350 residues (3,437 chains). We then required that the modelled residues cover at least 95% of the UniProt canonical length, so that the search sequence and the structure are practically the same protein. The fraction of the UniProt sequence covered by the mapped segments in SIFTS is an upper bound of this coverage, because it includes residues without coordinates. We therefore downloaded the coordinates (RCSB PDB; first model, author chain ID, primary alternative location) only for the 2,531 chains whose upper bound was at least 90%, and counted the modelled residues that map to UniProt. A total of 1,836 chains reached 95% coverage.The chain coordinates were then trimmed to the residues mapped to UniProt, which removes expression tags and other residues that are not part of the natural protein. The search sequence of each query was the full UniProt canonical sequence, and the trimmed chain was used as the query structure.

To obtain structurally independent queries, we compared all kept chains with each other with Foldseek (van Kempen et al., 2024) in TM-align mode (‘--alignment-type 1 --exhaustive-search 1’). Going through the chains in the random order, a chain was kept only if both directional TM-scores to every chain already kept were below 0.5 (444 chains). The first 100 chains of this list were used as queries.

NEBULA and DIAMOND were run with the UniProt sequence of each query against the metazoa dataset. NEBULA was run with top-k = 30. DIAMOND 2.1.9 was run three times with *--more-sensitive* and with a different E-value cutoff each time. The first search kept the 30 best hits of each query with E ≤ 1 (top-30 list). This cutoff is more permissive than the DIAMOND default (E ≤ 10⁻³) and lets weak matches into the list. This is the DIAMOND result that was compared with NEBULA. A query was labelled *hard* if it had no DIAMOND hit or if its best hit (highest bit score) had less than 50% sequence identity, as reported by DIAMOND over the aligned region, and *easy* otherwise (70 hard and 30 easy queries; 22 queries had no hit). The second search kept all hits with E ≤ 10⁻³ (*significant list*; up to 20,000 hits per query) and the third all hits with E ≤ 10 (*relaxed list*; up to 20,000 hits per query). These two lists were used to classify the NEBULA hits. The limit of 20,000 hits was never reached by DIAMOND (at most 2,908 hits per query in the significant list and 3,351 in the relaxed list). For each query, we then checked whether the NEBULA hits were also found by DIAMOND. A NEBULA hit was assigned to the DIAMOND top-30 group if the same protein was in the *top-30 list* of that query. If not, it was assigned to the DIAMOND significant group when the protein was in the *significant list,* and otherwise to the DIAMOND relaxed-only group when it was in the *relaxed list*. NEBULA hits that were in none of the three lists, that is, proteins that DIAMOND does not report even at E ≤ 10, were called *NEBULA-only hits*.

All structures of retrieved hits were predicted with ESMFold (‘facebook/esmfold_v1’, ‘transformers’ 5.12.1, PyTorch 2.12.1) (Lin et al. 2023), with the whole model in 32-bit floating point, TF32 disabled, trunk chunk size 64 and the default number of recycles (4). The proteins to be folded were the union of the NEBULA top-30 and DIAMOND top-30 hits (3,986 unique proteins), minus six proteins with unknown residues (X), which were excluded from the analysis (3,980). Of these, 3,948 proteins of up to 1,000 residues were folded on a GPU (NVIDIA RTX 3090 Ti, 24 GB), and 32 proteins of 1,014–3,336 residues were folded on CPU with the same script and the same model settings. For each model, the mean pLDDT over the Cα atoms was recorded. As a baseline, 1,000 proteins were sampled at random (seeded) from the metazoa dataset, with lengths following the length distribution of the hits (within ±5% of lengths drawn from the hits), and folded in the same way. Before analysis, the CA sequence of each model was checked against the input sequence (no mismatches in the 3,980 hit models and the 1,000 baseline models).

Each query structure was compared with all hit models and with all baseline models with Foldseek in TM-align mode (‘--alignment-type 1 --exhaustive-search 1 -e inf --max-seqs 100000’; commit 463739e). The TM-score normalised by the query length (qTM) was used, and a hit was said to share the fold of the query when qTM ≥ 0.5 (Zhang & Skolnick 2004). The fraction of hits that share the fold was compared between NEBULA-only hits, the other groups of NEBULA hits, the DIAMOND hits and the baseline pairs.

The main measure of sequence identity was the number of identical aligned residues divided by the query length (‘nident/qlen’) in the Foldseek structural alignment, and a hit was counted only when the alignment covered at least 80% of the query. Two sequence-alignment measures were calculated for the same pairs with parasail 1.3.4 (Daily, 2016) (BLOSUM62, gap opening 11, extension 1): a semi-global alignment with free end gaps on the hit, with identical residues divided by the length of the UniProt query sequence, and a Smith–Waterman local alignment with identical residues divided by the aligned length. For each query, we counted the hits that share the fold of the query (qTM ≥ 0.5) and have a sequence identity below 30%, the range in which alignment-based searches lose sensitivity (the twilight zone). Identity was measured as defined above (Foldseek nident/qlen, query coverage ≥ 0.8). To compare the two methods at the same list length, the NEBULA list of each query was truncated to the number of hits that DIAMOND returned for that query, so that queries without DIAMOND hits contribute no difference. The primary analysis compared these counts between NEBULA and DIAMOND for the hard queries with a two-sided Wilcoxon signed-rank test on the per-query counts (pairs with a zero difference were discarded); the same comparison was made for all queries. The ratio of the total counts is given with a 95% confidence interval from 2,000 bootstrap resamples of the queries. Counts were also calculated in identity intervals (<20, 20–25, 25–30, 30–35 and 35– 40%) and, cumulatively, below thresholds of 20, 25, 30, 35 and 40%. For the five intervals of each panel, the Wilcoxon p-values were adjusted by the Benjamini–Hochberg procedure, and adjusted values below 0.05 were taken as significant. As a sensitivity analysis, hits with a model of mean pLDDT below 50 were excluded. Models with a mean pLDDT below 50 were more frequent among NEBULA hits than among DIAMOND hits (8.1% against 1.0%; 11.9% of the NEBULA-only hits) and among random proteins (19.7%). A model of such quality rarely scored as the query fold (3 out of the 238 low-confidence NEBULA-only hits, 1.3%), so excluding them changed the interval counts by at most one hit and raised the fractions that share the fold.

### Statistical analyses

All statistical tests were two-sided. Paired comparisons of retrieval performance between NEBULA and DIAMOND were performed using Wilcoxon signed-rank tests. Differences in orthogroup size, query length and predicted disorder between independent groups were assessed using Mann–Whitney tests, while comparisons among three AP classes were performed using Kruskal–Wallis tests. Differences in the proportions of fully disordered proteins were evaluated using chi-square tests with continuity correction, or Fisher’s exact tests when comparing putative orphan proteins with orthogroup queries. Taxonomic composition analyses used PERMANOVA and PERMDISP, with 999 permutations, as described above. Interquartile ranges represent the 25th–75th percentiles.

Analyses were performed in Python 3.11 using NumPy v2.4.6, pandas v3.0.3, SciPy v1.17.1, scikit-learn v1.9.0 and matplotlib v3.9.2. Random sampling procedures used fixed seeds to ensure reproducibility.

## RESULTS

### An extensive embedding reference database spanning the Eukaryote Tree of Life

NEBULA provides a reference database of approximately 135 million protein embeddings from 5,980 proteomes, spanning animals, plants, fungi, protists and Asgard archaea. This database is similar in magnitude to UniProtKB, which counts with ca. 154 millions of proteins as of December 2026 (release 2026_04). NEBULA’s database integrates protein embeddings with taxonomic information and functional annotations, allowing researchers to retrieve and characterize molecular neighbours across a broad representation of the tree of life. The metazoan reference dataset used for the retrieval benchmarks comprised 22,958,197 proteins from 960 species. The collection also includes UniProt proteins with experimentally supported GO annotations, providing a functional reference for the interpretation of embedding similarities.

### NEBULA accurately retrieves evolutionarily related proteins among its closest neighbours

To evaluate the ability of NEBULA to recover evolutionarily related proteins, we performed a systematic analysis of 5,028 animal orthogroups, using one human protein per orthogroup as a query. We compared the retrieval performance of NEBULA and DIAMOND against the same metazoan reference database, considering protein hits belonging to the query orthogroup as correct recoveries (i.e., true positives). Within the first ten hits, the mean per-query precision of NEBULA (92.1%) approached that of DIAMOND (96.1%), and the median was 100% for both tools up to *k* = 50 (Fig. 2A). However, the difference between methods increased with search depth: at *k* = 100, mean precision was 79.5% for NEBULA and 93.2% for DIAMOND. At deeper ranks, the comparison was further affected by differences in how the methods report hits, as DIAMOND’s E-value threshold ends its lists when hits are no longer significant, whereas NEBULA returns the requested number of neighbours regardless of their embedding similarity. Across the complete ranked lists, DIAMOND achieved a higher average precision (AP; mean 0.744 vs. 0.398; median 0.841 vs. 0.381; paired Wilcoxon test, *p* < 10⁻³⁰⁰). This advantage was consistent across the four orthogroup size classes (mean AP, NEBULA vs. DIAMOND: 0.343 vs. 0.605, 0.369 vs. 0.710, 0.445 vs. 0.822 and 0.241 vs. 0.573, for classes of increasing size).

**Figure 2.**
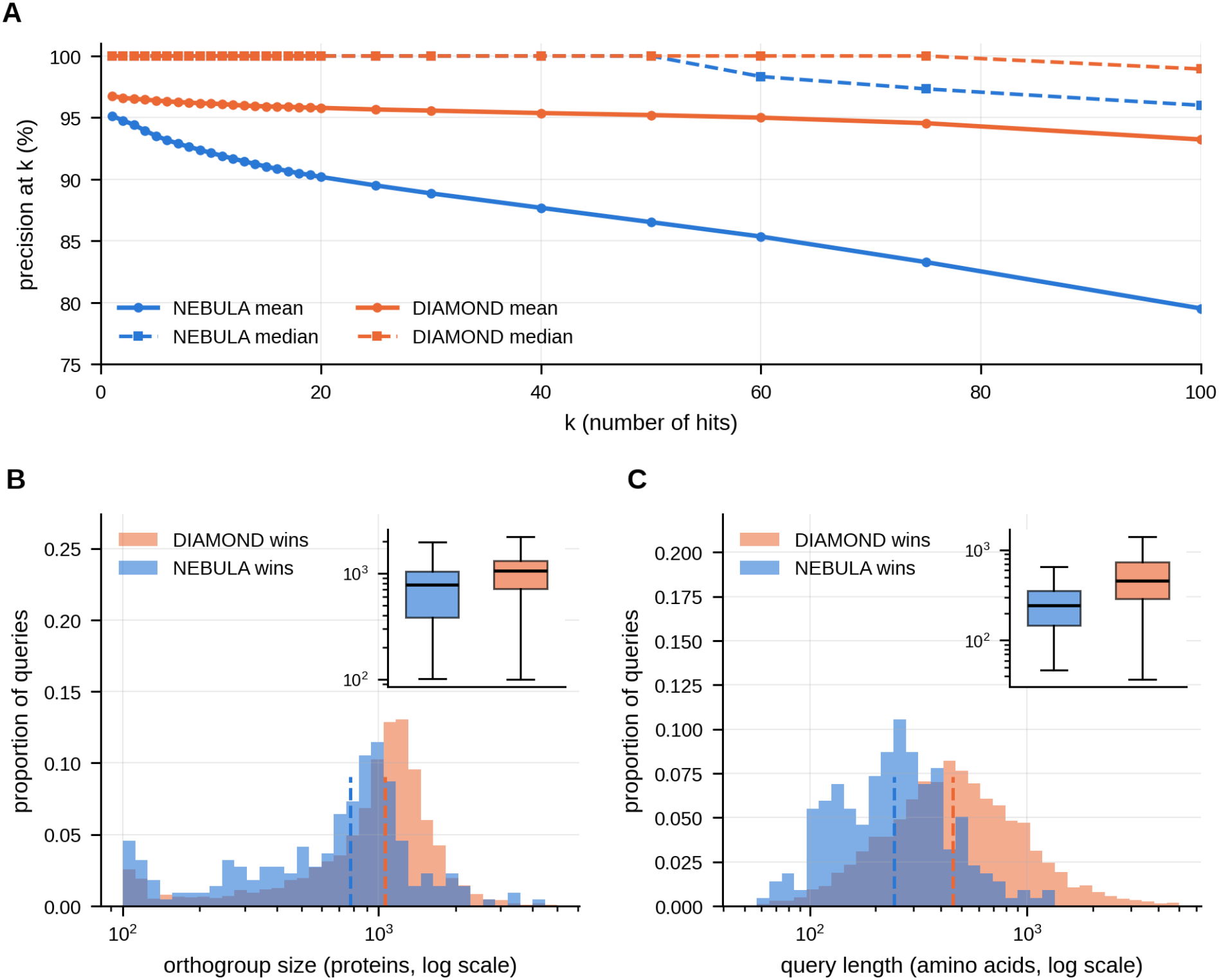
Retrieval performance of NEBULA and DIAMOND across 5,028 animal orthogroups. (A) Precision among the first *k* non-self hits for NEBULA (blue) and DIAMOND (orange). Solid and dashed lines represent the mean and median precision across queries, respectively. (B) Orthogroup size and (C) query protein length (amino acids) for orthogroups in which NEBULA (blue; *n* = 218) or DIAMOND (orange; *n* = 4,804) achieved higher average precision (AP). Histograms show the proportion of queries within each group across 35 equally spaced bins on a logarithmic scale, with proportions summing to one within each group. Dashed vertical lines indicate group medians (orthogroup size: 776 for NEBULA and 1,061 for DIAMOND; query length: 244 and 454 amino acids, respectively). Box plots summarize the same distributions, with boxes representing the interquartile range, central lines indicating medians, and whiskers extending to 1.5 times the interquartile range (outliers omitted). Both orthogroup size and query length differed significantly between NEBULA and DIAMOND wins (Mann-Whitney tests, *p* = 3.7 × 10⁻¹⁵ and *p* = 7 × 10⁻³⁹, respectively).

Although DIAMOND performed better overall, NEBULA achieved higher AP in 218 orthogroups. Notably, for 30 of these 218 queries (13.8%), DIAMOND retrieved almost none of the orthogroup members (AP < 0.05). To investigate whether particular characteristics of the protein families or queries were associated with NEBULA’s relative advantage, we compared orthogroup size and query length between the two groups. Orthogroups for which NEBULA performed better tended to be smaller than those for which DIAMOND performed better (median 776 vs. 1,061 proteins; Mann–Whitney test, *p* = 3.7 × 10⁻¹⁵; Fig. 2B). Similarly, NEBULA-winning queries were shorter than DIAMOND-winning queries (median 244 vs. 454 amino acids; *p* = 7 × 10⁻³⁹; Fig. 2C). To determine whether these characteristics were associated with the magnitude of retrieval performance, we divided NEBULA-winning queries into three AP classes (<0.4, 0.4– 0.6 and 0.6–1.0; 65, 42 and 111 queries, respectively). Neither orthogroup size nor query length differed significantly between these classes (Kruskal–Wallis test, *p* = 0.17 and *p* = 0.77, respectively; Supplemental Fig. 1). In contrast, among queries for which DIAMOND performed better, both variables differed between AP classes (*p* = 9.9 × 10⁻²⁵ and *p* = 4.3 × 10⁻¹⁵), with higher AP associated with larger orthogroups and shorter queries (Spearman’s ρ = 0.18 and −0.22, respectively; Supplemental Fig. 1).

Because embedding searches rank proteins by cosine similarity, we next investigated whether this score could provide an empirical indication of retrieval reliability. For the 5,028 human queries, precision among the first ten hits depended strongly on cosine similarity (Table 1). Hits with cosine similarity ≥0.95, which accounted for 81% of the top-ten hits, belonged to the query orthogroup in 96.8% of cases. Precision decreased to 85.0% for cosine similarities between 0.90 and 0.95, 57.8% between 0.85 and 0.90, and 43.1% between 0.80 and 0.85. Precision remained relatively high for the highest similarity interval at increasing search depths (95.9% at rank 50 and 94.2% at rank 100), whereas it decreased more substantially in lower similarity intervals (41.6% at rank 50 and 33.6% at rank 600 for similarities between 0.80 and 0.85). Overall, hits with cosine similarity ≥0.90, representing 93% of the top-ten hits, recovered members of the query orthogroup with 95.4% precision. These results indicate that NEBULA’s closest neighbours frequently recover evolutionarily related proteins, and that cosine similarity provides an informative, although context-dependent, measure of retrieval reliability.

### Conserved single-copy genes reveal differences in comprehensive family retrieval

To further investigate retrieval performance under conditions in which sequence-based searches are expected to identify homologous proteins reliably, we focused on 782 conserved single-copy BUSCO genes included among the 5,028 orthogroup queries. For these highly conserved genes, both methods achieved higher AP than in the complete dataset (NEBULA: 0.562 vs. 0.398; DIAMOND: 0.903 vs. 0.744), with a similar difference between methods (0.34 and 0.35, respectively). Within the first ten hits, the mean precision of NEBULA was 97.3%, close to the 99.0% achieved by DIAMOND. All ten hits belonged to the query orthogroup for 91.2% of queries (713 of 782) with NEBULA and 94.1% (736 of 782) with DIAMOND.

As observed in the complete orthogroup benchmark, differences between the methods became more apparent at greater search depths. The median recall at *k* = *R*, where *R* represents the number of retrievable orthogroup members, was 60.3% for NEBULA and 94.7% for DIAMOND. To illustrate how this behaviour varied among conserved genes, we selected six BUSCO genes whose orthogroups contained between 900 and 1,500 retrievable members, representing different percentiles of NEBULA’s AP distribution (Supplementary Table 2; Fig. 3). For four of these genes (PCNA, MESD, the CTD phosphatase and the transglutaminase-like protein), the recall and precision of the two methods were practically identical up to *k* = 500, with precision of at least 97%. Beyond this depth, NEBULA’s recall plateaued while DIAMOND’s continued to increase, so that at *k* = 1,500 recall ranged from 29% to 94% for NEBULA and from 89% to 99% for DIAMOND. For the two genes with the lowest NEBULA AP (AATF and the Sec1-like protein), precision decreased after the first 100-250 hits. Together, these results indicate that NEBULA reliably identifies the closest members of highly conserved families, whereas sequence-based searches remain more effective for their comprehensive recovery.

**Figure 3.**
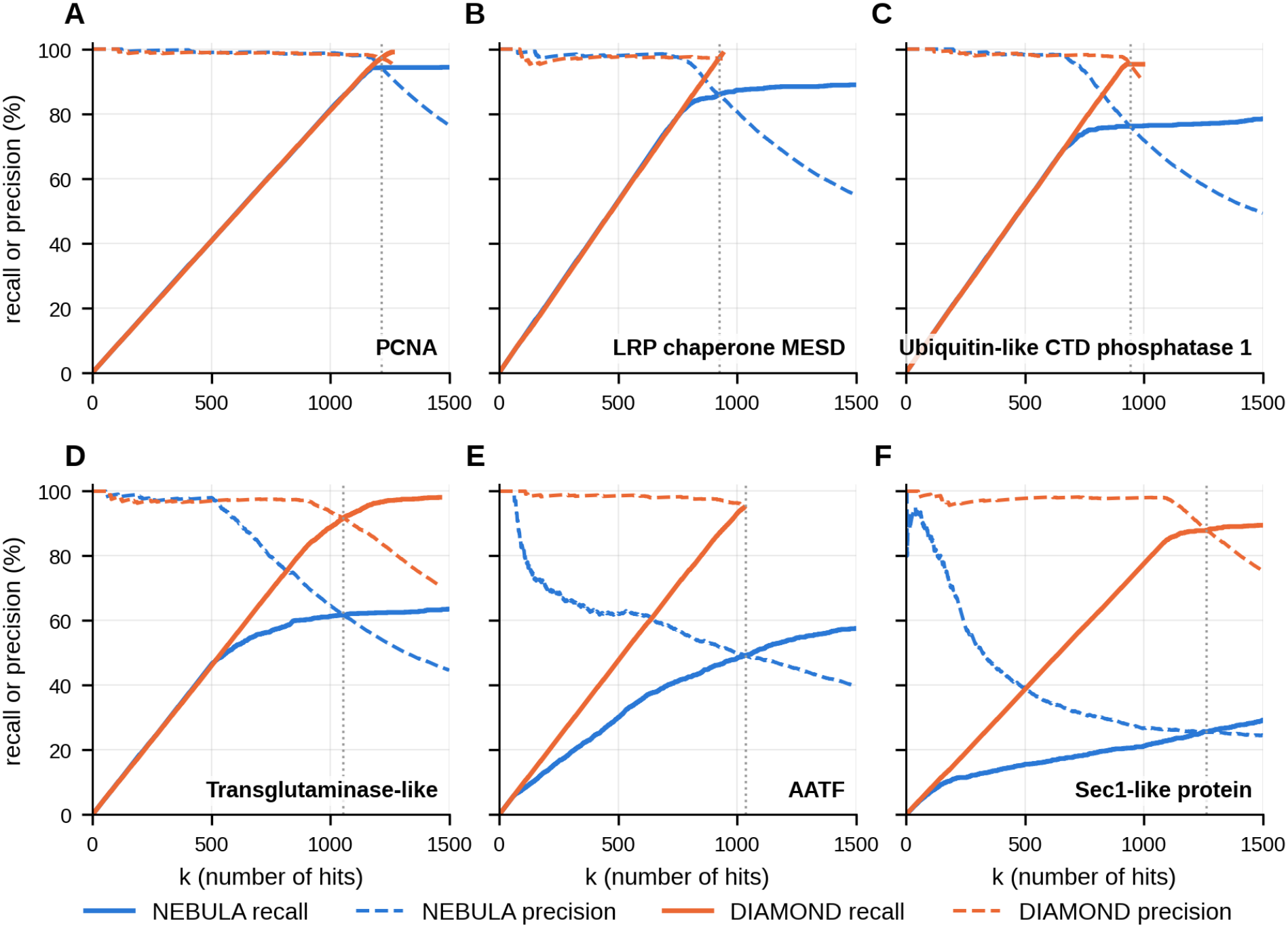
Retrieval performance of NEBULA and DIAMOND across six representative conserved single-copy BUSCO genes. Recall (solid lines) and precision (dashed lines) are shown as a function of the number of retrieved non-self hits (*k*, up to 1,500) for NEBULA (blue) and DIAMOND (orange). Recall represents the proportion of retrievable orthogroup members recovered among the first *k* hits, whereas precision represents the proportion of hits belonging to the query orthogroup. Dotted vertical lines indicate *k* = *R*, where *R* is the total number of retrievable orthogroup members, corresponding to the search depth at which complete recovery would be theoretically possible. The six genes are (A) PCNA (*R* = 1,214), (B) LRP chaperone MESD (*R* = 924), (C) ubiquitin-like CTD phosphatase 1 (*R* = 942), (D) transglutaminase-like protein (*R* = 1,054), (E) AATF (*R* = 1,035) and (F) Sec1-like protein (*R* = 1,263). Genes were selected from 782 conserved single-copy BUSCO genes, restricting the analysis to orthogroups containing 900–1,500 retrievable members and choosing representatives closest to the 10th, 25th, 50th, 75th and 90th percentiles of NEBULA’s average precision (AP) distribution, together with one gene in the upper 1% (PCNA). AP values for NEBULA and DIAMOND, respectively, were 0.94 and 0.97 (A), 0.87 and 0.95 (B), 0.77 and 0.93 (C), 0.61 and 0.94 (D), 0.39 and 0.93 (E), and 0.20 and 0.89 (F).

### Intrinsic disorder is enriched among proteins for which NEBULA outperforms DIAMOND

Given that NEBULA performed better than DIAMOND for a subset of orthogroups, we next asked whether this advantage was associated with intrinsic disorder, a protein property that may influence the relationship between sequence similarity and molecular characteristics. We quantified disorder among the 5,028 human queries using two complementary approaches. First, using IDRome annotations (Tesei et al., 2024), we mapped 4,018 queries to the database. Proteins classified as fully disordered were 5.5 times more frequent among NEBULA wins (10 of 152, 6.6%) than among DIAMOND wins (46 of 3,861, 1.2%; chi-square test, *p* = 2 × 10⁻⁷). However, the median fraction of disordered residues did not differ significantly between the two groups (0.239 vs. 0.179; *p* = 0.21; Supplemental Fig. 2).

We then predicted intrinsic disorder with metapredict V3 (Lotthammer et al., 2024) for all 5,028 queries, classifying proteins as fully disordered when more than 80% of their residues were predicted to be disordered. This analysis confirmed an enrichment of fully disordered proteins among NEBULA wins (19 of 218, 8.7%) compared with DIAMOND wins (224 of 4,804, 4.7%; 1.9-fold enrichment; chi-square test, *p* = 0.01). NEBULA-winning queries also had a higher median fraction of disordered residues (0.258 vs. 0.202; Mann–Whitney test, *p* = 0.007; Supplemental Fig. 2). Thus, intrinsic disorder was associated with an increased likelihood of NEBULA outperforming DIAMOND.

### The molecular neighbourhoods of putative orphan proteins reflect distinct protein properties

We next investigated whether NEBULA could reveal informative molecular neighbourhoods for proteins lacking detectable homologues by conventional sequence searches. These putative orphan proteins represent a particularly challenging case, as their evolutionary relationships cannot be readily established through sequence similarity. We identified 257 putative orphans among 626 filtered human singleton proteins, defined as proteins without orthogroup assignments and without significant DIAMOND hits other than themselves (E ≤ 10⁻³). We first investigated whether these proteins differed in their intrinsic disorder from proteins with established orthogroup membership. Putative orphans were strongly enriched in fully disordered proteins: 64.8% contained more than 80% predicted disordered residues, compared with 4.8% of the 5,028 orthogroup queries (Fisher’s exact test, *p* = 4 × 10⁻¹³²). Their mean disordered fraction was also substantially higher (0.78 vs. 0.28; Mann–Whitney test, *p* = 6 × 10⁻⁸⁵).

We then examined the molecular similarities recovered by NEBULA for these proteins. The median cosine similarity of the first ten hits of the orphans, pooled across queries, was 0.882 (interquartile range 0.843–0.920), within the 0.85–0.90 band. For orthogroup queries, 57.8% of first-ten hits in this band belonged to the query’s orthogroup (Table 1). As a descriptive reference, the tenth-highest embedding distance (based on cosine similarity) between each orphan and randomly sampled proteins from the metazoan database had a median of 0.347 (interquartile range 0.277–0.452), whereas the tenth nearest neighbour recovered by NEBULA had a median similarity of 0.868 (0.831–0.908). Thus, the nearest neighbours occupied regions of embedding space substantially closer to the queries than randomly sampled proteins, although this comparison does not establish whether the associations reflect evolutionary relationships or other molecular properties.

To investigate the characteristics of these neighbourhoods, we examined the orthogroup assignments and sequence lengths of the retrieved proteins. The 100 nearest neighbours of each orphan were predominantly singletons, representing 85.5% of the 25,700 retrieved hits, compared with 22.4% of proteins in the complete metazoan reference database. The median proportion of singleton hits per orphan was 94.0% (interquartile range 82.0–98.0%), and 253 of the 257 orphans exceeded the proportion observed in the reference database (Wilcoxon signed-rank test, *p* = 8.5 × 10⁻⁴⁴). Retrieved proteins were also substantially shorter than expected from the reference collection: their median length was 71 amino acids (interquartile range 19–133), and 58.1% were shorter than 100 amino acids, compared with 130 amino acids and 9.3% for randomly sampled singletons, and 222 amino acids and 3.5% for random proteins from the complete database. The proportion of hits shorter than 100 amino acids exceeded that of the corresponding random samples for 177 and 194 of the 257 orphans, respectively (Wilcoxon signed-rank tests, *p* = 4.7 × 10⁻²⁷ and 8.9 × 10⁻³²; Fig. 4A).

**Figure 4.**
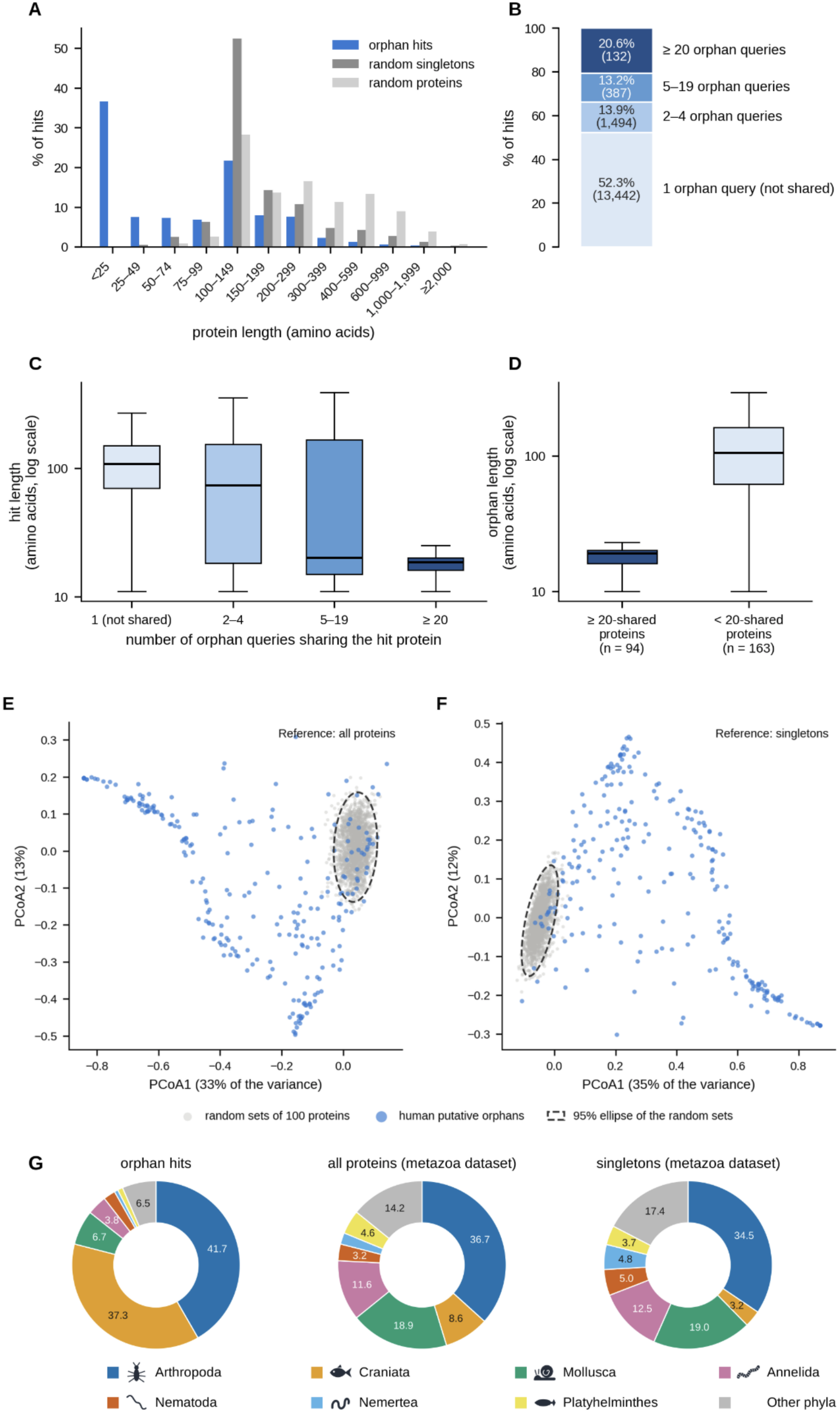
Molecular characteristics and taxonomic composition of human putative orphan protein neighbourhoods in embedding space. (A) Length distribution of the 100 nearest neighbours retrieved for each of the 257 putative orphan proteins (25,700 hits; blue), compared with 100 random samples of 25,700 proteins drawn from either singleton proteins (dark grey) or the complete metazoan reference database (light grey). Distributions are expressed as the percentage of hits within each protein length class, with random samples represented by their mean percentages. (B) Extent of sharing of retrieved proteins among orphan queries. The 25,700 hits are classified according to the number of orphan queries retrieving the same protein (1, 2–4, 5–19 or ≥20 queries). Percentages refer to the total number of hits, whereas numbers in parentheses indicate the number of distinct proteins in each category (15,455 in total). (C) Distribution of retrieved protein lengths according to the number of orphan queries sharing each hit. (D) Length distributions of the 94 orphan queries retrieving at least one of the 132 proteins shared by ≥20 orphans, compared with the remaining 163 orphan queries. In (C) and (D), boxes indicate the interquartile range, central lines represent medians, and whiskers extend to 1.5 times the interquartile range; outliers are omitted. (E, F) Principal coordinates analysis (PCoA) of Bray–Curtis dissimilarities in phylum composition between the 100 nearest neighbours of each of the 257 putative orphan proteins (blue points) and randomly sampled reference sets (grey points). Random expectations were generated by multinomial sampling according to the phylum composition of the reference database (100 replicates of 257 sets, each containing 100 proteins), with 2,000 sets randomly selected for visualization. Reference distributions correspond to (E) all proteins in the metazoan database and (F) proteins without orthogroup assignments (singletons). Dashed ellipses represent 95% reference regions estimated from the covariance of the random sets, and axes indicate the proportion of variation explained by each principal coordinate. Phylum composition differed significantly between orphan neighbourhoods and random expectations, with group identity explaining 30% (E) and 37% (F) of the Bray–Curtis variation (PERMANOVA, median R² across 100 replicates; ranges 0.295–0.308 and 0.367–0.379, respectively; *p* ≤ 0.001 in all replicates, 999 permutations). Orphan neighbourhoods also showed greater taxonomic dispersion than random sets (mean distance to group centroid: 0.39 for orphan neighbourhoods vs. 0.19 and 0.20 for random sets in E and F, respectively; PERMDISP, *p* ≤ 0.001 in all replicates). (G) Mean phylum composition (%) of orphan neighbourhoods, averaged across the 257 queries, compared with the taxonomic composition of the complete metazoan reference database and its singleton subset. The seven most abundant phyla across the three groups are shown individually, with the remaining phyla grouped as “Other phyla”.

We next examined whether these orphan neighbourhoods were dominated by a limited number of recurrent proteins or distributed across more diverse regions of embedding space. The 25,700 hits corresponded to 15,455 different proteins, of which 87.0% were retrieved for only one orphan (13,442 proteins, representing 52.3% of all hits). No individual protein accounted for more than 0.3% of the hits. However, a small group of 132 proteins (0.85% of distinct proteins) was shared by 20 or more orphans and accounted for 20.6% of the retrieved hits (Fig. 4B). These recurrent proteins were extremely short (median 18 amino acids, range 11–27) and were retrieved by only 94 orphan queries, which were also short (median 19 amino acids; Fig. 4C,D). In contrast, the remaining 163 orphans were longer (median 105 amino acids) and did not retrieve any of these recurrent proteins. Their hits were also more diverse: 92.1% of distinct proteins were not shared with another orphan, accounting for 79.6% of their hits. Together, these results indicate that putative orphans do not converge towards a single central region of embedding space, but instead recover neighbourhoods with different degrees of similarity and sharing, strongly associated with protein length.

We further investigated whether the taxonomic composition of orphan neighbourhoods differed from that expected from the representation of taxa in the reference database. The median Bray-Curtis dissimilarity between the phylum composition of an orphan’s 100 nearest neighbours and that of the reference was 0.49 for all metazoan proteins and 0.54 for singleton proteins, whereas random samples of 100 proteins had a median dissimilarity of 0.15 (95th percentile 0.20). Accordingly, 91.7% and 94.5% of orphan neighbourhoods, respectively, exceeded the 95th percentile of the corresponding random distributions (Fig. 4E,F). Craniata was overrepresented among orphan hits (mean 37.3%; Fig. 4G), although its contribution varied substantially among queries (median 29.0%, interquartile range 7.0–65.0%), compared with 8.6% in the complete metazoan reference and 3.2% among its singletons. Group identity explained 30% and 37% of the Bray–Curtis variation in phylum composition relative to all proteins and singletons, respectively (PERMANOVA, median R² across 100 replicates; *p* = 0.001 in all replicates). Orphan neighbourhoods were also more heterogeneous in their taxonomic composition than random samples, with greater dispersion around their group centroid (mean distance 0.39 vs. 0.19-0.20; PERMDISP, *p* = 0.001 in all replicates; Fig. 4E,F).

Finally, we visualized the distribution of putative orphan proteins and their nearest neighbours using UMAP (Supplemental Fig. 3). Most orphan queries and their hits occupied regions of embedding space associated with shorter proteins than the bulk of randomly sampled proteins (Supplemental Fig. 3A,B). In contrast, the hits of non-orphan singleton queries were distributed across a broader region of embedding space. Some orphan neighbourhoods also formed separate compact groups, as observed for the hits of orthogroup-associated queries such as BUSCO genes (Supplemental Fig. 3C). These observations indicate that nearest-neighbour searches identify structured regions of embedding space even for proteins without detectable sequence homologues, although the observed organization is strongly influenced by molecular properties such as protein length and intrinsic disorder.

### NEBULA retrieves structurally similar proteins with high sequence-divergence

As mentioned before, one major challenge in comparative genomics is investigating poorly characterized proteins from non-model organisms. In this direction, we assessed NEBULA’s ability to retrieve proteins sharing structural features despite extensive sequence divergence. We focused on the retrieval of proteins with less than 30% sequence identity with proteins in the reference dataset, a range in which conventional sequence-based searches often lose sensitivity.

We used 100 structurally independent PDB chains as queries. We classified a query *hard* when DIAMOND, in a permissive search (E ≤ 1), returned no hit for it or when its best hit had less than 50% sequence identity over the aligned region (i.e DIAMOND finds no close sequence relative to the query), and as *easy* when DIAMOND found a hit with at least 50% identity. Out of the 100 PDB chains, 70 were *hard queries*, including 22 for which DIAMOND returned no hits, and 30 were *easy queries*. Each query was searched with NEBULA and DIAMOND against the metazoa reference dataset. The NEBULA top-30 lists contained 2,996 hits and the DIAMOND top-30 lists 1,599 hits. DIAMOND returned fewer than 30 hits for most queries, on average 16 per query. The 3,980 distinct hit protein structures, predicted with ESMFold, were compared to their queries’ using Foldseek. 53.2% of the 1,998 NEBULA-only hits (i.e. that were absent from all three DIAMOND lists down to E ≤ 10) shared the fold of the query (Fig. 5A), and the fraction was 60.2% when only models with a mean pLDDT of at least 50 were considered. In contrast, only 0.20% of the random 100,000 pairs between the queries and 1,000 proteins of matching length, shared the same fold, and 0.24% when pLDDT>=50. NEBULA hits that DIAMOND also reported shared the fold in 95.5% of cases for the *top-30 list* (534 hits), 97.4% for the *significant list* (416 hits) and 95.8% for the *relaxed list* (48 hits), similar to the 92.9% of the DIAMOND top-30 hits themselves (1,599 hits). Among the 1,062 NEBULA-only hits that shared the fold, 911 (86%) were aligned over at least 80% of the query and had a sequence identity below 30%; they came from 64 of the 100 queries, including 53 of the 70 hard queries. We then compared NEBULA and DIAMOND at the same list length (i.e. with the NEBULA list of each query truncated to the length of its DIAMOND list). For the *hard queries*, NEBULA yielded 561 such hits and DIAMOND 537 (ratio 1.04, 95% confidence interval 0.91–1.21; Wilcoxon signed-rank test, p = 0.30). For all 100 queries, NEBULA yielded 713 hits and DIAMOND 620 (ratio 1.15, 95% confidence interval 1.00–1.34; p = 0.017). The 30 easy queries contributed 152 NEBULA hits and 83 DIAMOND hits to this difference. Taking into account sequence similarities based on sequence alignments, the ratios were larger. With identities calculated using a semi-global sequence alignment, the ratio of NEBULA to DIAMOND hits was 1.21 for the hard queries (95% confidence interval 1.01–1.50; p = 0.028) and 1.36 for all queries (95% confidence interval 1.14–1.70; p = 0.0003). With identities from a Smith–Waterman local alignment, the ratios were 1.19 for the hard queries (95% confidence interval 0.95–1.58; p = 0.091) and 1.36 for all queries (95% confidence interval 1.09–1.80; p = 0.003). The overall ratios hid a clear dependence on sequence identity (Fig. 5B). For the *hard queries*, NEBULA retrieved more same-fold hits than DIAMOND below 20% identity (q = 6×10⁻⁵). In every interval from 20% upwards DIAMOND retrieved more. The same pattern was found for all queries (Supplemental Fig. 4). Taking into account identities from sequence alignments the interval in which NEBULA leads moved with the measure: 20–25% for the semi-global alignment (q = 0.001) and for the Smith–Waterman alignment (q = 8×10⁻⁵), with DIAMOND ahead at 30–35% (semi-global q = 2×10⁻⁴).

**Figure 5.**
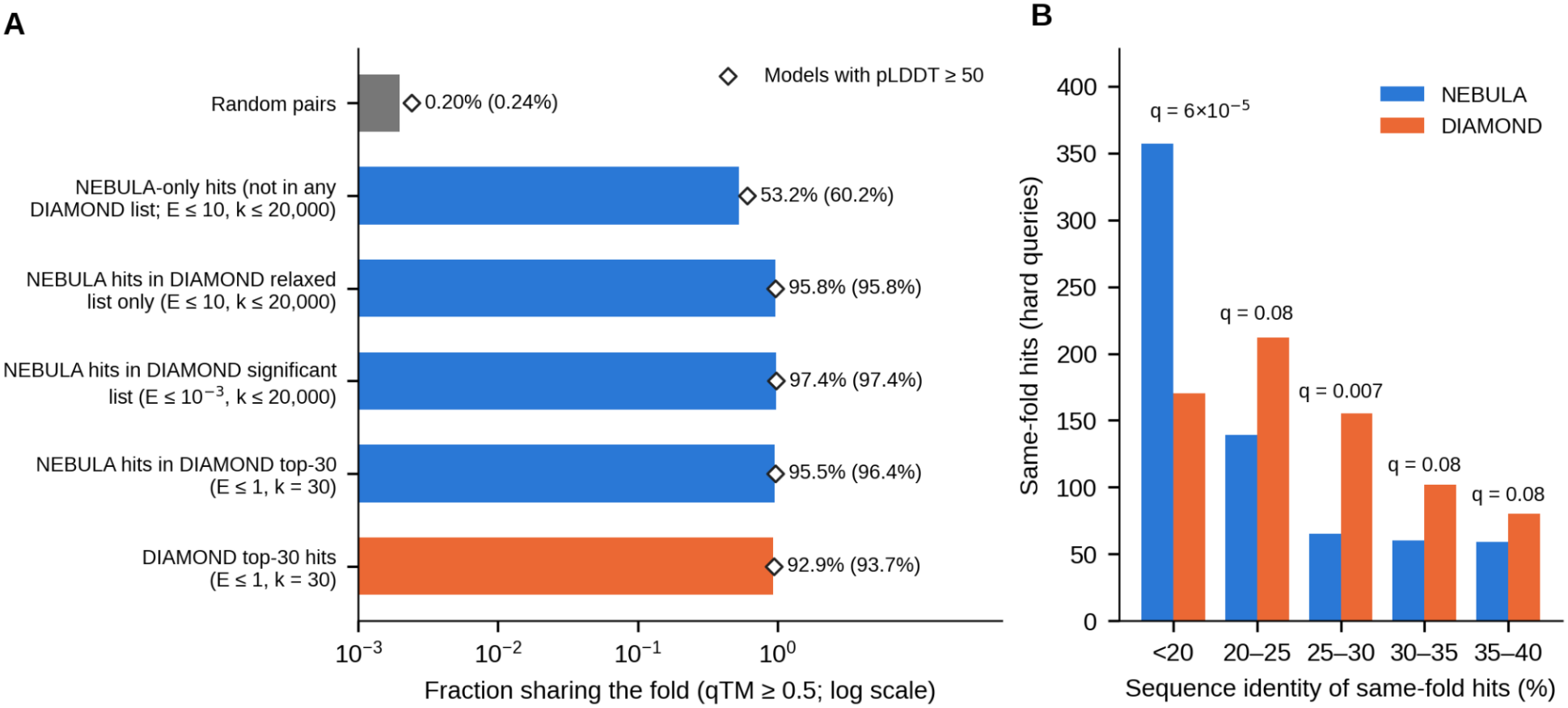
NEBULA retrieves structurally similar proteins at low sequence identity that DIAMOND does not report. (A) Fraction of hits that share the fold of the query (qTM ≥ 0.5; log scale). Top bar (grey): random protein pairs, length-matched to the hits. Blue bars: NEBULA top-30 hits, grouped by whether DIAMOND also reports the same protein for the same query. DIAMOND (--more-sensitive) was run with three increasingly permissive settings: a top-30 list (the best 30 hits with E ≤ 1), a significant list (all hits with E ≤ 10⁻³, at most 20,000 per query) and a relaxed list (all hits with E ≤ 10, at most 20,000 per query; the limit was not reached for any query). Each NEBULA hit was assigned to the first list, in this order, that contains it: DIAMOND top-30; DIAMOND significant list; DIAMOND relaxed list only (a weak match, 10⁻³ < E ≤ 10); or NEBULA-only hits, which DIAMOND does not report in any of the three lists, not even at E ≤ 10. Orange bar: DIAMOND top-30 hits. Bars show all hits; diamond symbols and the values in parentheses show the fraction among models with mean pLDDT ≥ 50. (B) Number of hits that share the fold of the query (qTM ≥ 0.5, Foldseek TM-align mode) in each interval of sequence identity, for NEBULA (blue) and DIAMOND (orange), for the *hard queries*. The NEBULA list of each query was cut to the length of its DIAMOND list (top-30, E ≤ 1, `--more-sensitive`). Identity was defined as the number of identical aligned residues divided by the query length, taken from the Foldseek structural alignment, and only hits aligned over at least 80% of the query were counted. q-values: two-sided Wilcoxon signed-rank tests on the per-query counts, adjusted by the Benjamini–Hochberg procedure.

For the 22 hard queries for which DIAMOND returned no hit at E ≤ 1, the NEBULA top-30 lists retrieved 659 hits, of which 183 (28%) shared the fold of the query. For 12 of these 22 queries, NEBULA returned at least one such hit with a sequence identity below 30% (139 hits in total). These queries do not contribute to the comparison at the same list length, which therefore understates NEBULA retrieval in the absence of a DIAMOND hit.

### Exact nearest-neighbour searches are computationally efficient

Finally, to assess the practical performance of NEBULA for large-scale protein searches, we compared its computational requirements with those of DIAMOND using 1, 10, 100 and 1,000 randomly selected human proteins searched against the metazoan reference database. Benchmarks were performed on an AMD Threadripper PRO 5995WX server with 64 cores and 128 threads, 503 GB RAM and an NVIDIA RTX A2000 12 GB GPU, limiting both methods to 32 threads. Query proteins had a median length of 437 amino acids (mean 560, range 65-4,655).

Embedding the query sequences with ProtT5 required 0.22-0.27 s per protein using the GPU and 1.5-3.0 s using the CPU (2.9 s per query for 100 queries). With the FAISS index already loaded into memory, exact nearest-neighbour searches took 4.1-4.3 s for one query, 6.0-6.3 s for ten, 7.7-8.6 s for 100 and 53-55 s for 1,000 queries, corresponding to approximately 0.054 s per query for the largest batch. Search times were largely independent of the number of requested hits (*k* = 10, 100 or 1,000). In comparison, DIAMOND required 68-82 s for between one and 100 queries, most of which corresponded to fixed database-loading time, and 139-153 s for 1,000 queries. Loading the NEBULA index represented its main fixed computational cost, requiring 481 s from a cold file cache and 52 s when files were already cached.

We next compared end-to-end performance, from a FASTA query file to the final table of retrieved hits (*k* = 100), to assess the computational requirements of complete search workflows. For a single query, both tools required approximately 80 s with a warm file cache. For 100 queries, NEBULA required 108 s with GPU embedding and 373 s using only the CPU, compared with 73 s for DIAMOND. For 1,000 queries, NEBULA required 361 s using the GPU, of which 221 s corresponded to embedding generation, compared with 142 s for DIAMOND. Thus, although exact nearest-neighbour retrieval was computationally efficient once the index was loaded, generating query embeddings and loading the reference database introduced substantial overhead in complete workflows. These results indicate that NEBULA is particularly suited to searches using precomputed embeddings or workflows in which the computational cost of loading reference indexes can be amortized across multiple queries.

## DISCUSSION

Protein language models are opening new opportunities for comparative molecular evolution by representing proteins in a space where similarity is not determined solely by residue-level sequence alignments. Previous studies have demonstrated that representations learned from protein sequences encode information associated with structural organization, molecular function and evolutionary relationships (Rives et al. 2021; Hie et al. 2022; Elnaggar et al. 2022; Lin et al. 2023; Fernández et al. 2026). However, the biological meaning of proximity in embedding space remains incompletely understood, particularly when proteins share molecular characteristics despite extensive sequence divergence or uncertain evolutionary relationships. Addressing this challenge requires not only improved representations, but also computational resources that make it possible to explore protein similarities systematically across large and taxonomically diverse collections. Here, we introduce NEBULA, a framework for navigating approximately 135 million protein embeddings from 5,980 proteomes spanning animals, plants, fungi, protists and Asgard archaea. By integrating an extensive reference database with exact nearest-neighbour searches and associated taxonomic and functional metadata, NEBULA makes protein embedding space accessible for comparative investigation at a scale that would be difficult to explore through individual protein comparisons. Our benchmarks demonstrate that embedding-based searches provide complementary information to conventional sequence alignments, while also identifying the circumstances in which their results require particular caution. Rather than providing an alternative measure of evolutionary distance, NEBULA establishes a searchable reference space in which different forms of molecular similarity can be investigated and interpreted in an evolutionary context.

An important consideration for the application of embedding-based searches is the extent to which retrieved neighbours correspond to established evolutionary relationships. Across more than 5,000 animal orthogroups, DIAMOND achieved substantially higher overall retrieval accuracy than NEBULA, confirming the continued importance of sequence-based approaches for comprehensive recovery of protein families (Buchfink et al. 2021). Nevertheless, NEBULA recovered members of the same orthogroup with high precision among its closest neighbours, including highly conserved single-copy genes, demonstrating that embedding proximity frequently corresponds to established protein-family relationships. This correspondence was strongly dependent on cosine similarity, with substantially higher precision among the closest neighbours than at lower similarity values. These results have practical implications for interpreting NEBULA searches: the highest-ranked hits can provide informative candidates for subsequent investigation, but similarity scores cannot be interpreted independently of the protein family, reference database or characteristics of the query. In particular, cosine similarity is not equivalent to an alignment-based significance statistic, and the empirical relationship between similarity and orthogroup recovery observed here should not be treated as a universal threshold for homology detection. The principal value of NEBULA therefore lies in providing a complementary representation of molecular similarity rather than replacing established methods for identifying homologues.

The complementary potential of embedding-based retrieval became apparent when investigating proteins with extensive sequence divergence. Conventional sequence comparisons become increasingly challenging as sequence identity approaches the twilight zone, even when proteins retain related structural properties (Rost 1999). In our structural benchmark, with 100 structurally independent queries, NEBULA and DIAMOND retrieved similar numbers of same-fold hits below 30% sequence identity when lists of equal length were compared. However, NEBULA retrieved 2.1 times as many same-fold hits as DIAMOND below 20% identity. This finding is consistent with previous studies demonstrating the utility of protein language models for detecting remote molecular similarities, including approaches based on residue-level embedding alignments and embedding-based sequence searches (Kaminski et al. 2023; Liu et al. 2024; Pantolini et al. 2024; Olson et al. 2025). Importantly, NEBULA does not require experimentally determined or predicted protein structures to perform these searches, making it a potentially useful complement to structure-based retrieval methods such as Foldseek (van Kempen et al. 2024). Although the benchmark deliberately focused on proteins for which conventional sequence searches were expected to be challenging, the results demonstrate that nearest-neighbour searches in embedding space can recover structurally similar proteins that are not identified among significant alignment-based hits. However, the conservation of a protein fold does not necessarily establish common ancestry, and embedding similarity alone cannot distinguish evolutionary relationships from structural resemblance arising through other processes. NEBULA should therefore be considered a means of identifying candidate molecular relationships that can subsequently be investigated using sequence alignments, structural comparisons and phylogenetic analyses, rather than as an independent method for establishing homology.

The analyses of intrinsically disordered and putative orphan proteins further illustrate both the potential and the limitations of interpreting embedding neighbourhoods. Intrinsically disordered proteins were enriched among the subset of orthogroup queries for which NEBULA outperformed DIAMOND, suggesting that embedding-based representations may retain information about molecular properties that are not readily characterized through conventional alignments. Intrinsically disordered regions frequently evolve under constraints associated with amino acid composition, short linear motifs and conformational properties rather than the maintenance of a stable three-dimensional fold (Wright and Dyson 2015; Tesei et al. 2024). Moreover, evolutionary analyses have shown that such regions can retain conserved functional characteristics despite extensive sequence divergence (Zarin et al. 2019). Our observations are consistent with the possibility that embeddings capture some of these properties, although intrinsic disorder alone does not explain the differences in retrieval performance between methods. The analysis of human putative orphan proteins provides a particularly informative illustration of this complexity. The evolutionary interpretation of orphan genes is inherently challenging because the absence of detectable sequence homologues can reflect lineage-specific gene emergence, extensive sequence divergence or limitations in comparative sampling (Tautz and Domazet-Lošo 2011). NEBULA recovered molecular neighbourhoods for these proteins that differed from the reference database in their sequence lengths, degree of neighbour sharing and taxonomic composition. However, these neighbourhoods were also strongly associated with characteristics such as protein length and intrinsic disorder, particularly among the shortest proteins. Consequently, their organization cannot be interpreted directly as evidence of previously undetected evolutionary relationships. More generally, these analyses demonstrate that NEBULA can characterize poorly explored regions of embedding space while highlighting the importance of distinguishing biological similarities from properties of the underlying representation. Future applications will benefit from background models controlling for protein length, composition and disorder, particularly when investigating proteins without independently established evolutionary relationships.

An important application of NEBULA is the systematic exploration of the functionally uncharacterized fraction of eukaryotic proteomes. Large-scale biodiversity genomics initiatives are rapidly expanding the availability of high-quality genomes from non-model organisms, revealing extensive protein diversity for which functional annotations and evolutionary relationships remain poorly established (Lewin et al. 2018; Martínez-Redondo et al. 2025). NEBULA could help bridge this gap by enabling proteins from newly sequenced organisms to be compared against a taxonomically broad reference space, including cases where conventional sequence searches fail to identify informative homologues (the so-called dark proteome). By examining the molecular properties, taxonomic distributions and predicted functions of their nearest neighbours, researchers could identify candidate relationships, investigate similarities among lineage-specific proteins and prioritize poorly characterized protein families for further analysis. In combination with functional annotation approaches such as FANTASIA (Martínez-Redondo et al. 2025; Pérez-Canales et al. 2026), this framework could facilitate the characterization of the eukaryotic dark proteome at a scale commensurate with the growing availability of biodiversity genomic resources. Importantly, these applications should be regarded as hypothesis-generating, with candidate evolutionary and functional relationships requiring independent validation.

The distinctive contribution of NEBULA lies in combining embedding-based retrieval with an extensive and taxonomically diverse reference resource designed for comparative investigation. Several existing approaches have demonstrated the potential of protein language models for remote similarity detection and protein retrieval, including pLM-BLAST, PLMSearch and NEAR (Kaminski et al. 2023; Liu et al. 2024; Olson et al. 2025). More recently, ProtFaiss has explored the integration of protein language model embeddings with FAISS indexing strategies for efficient retrieval (Wu et al. 2026). NEBULA builds on this developing field with a complementary emphasis on navigating a broad collection of precomputed embeddings, integrating taxonomic and functional metadata, and enabling searches across multiple reference datasets using exact nearest-neighbour retrieval. The possibility of supplying either protein sequences or previously computed embeddings facilitates the reuse of existing representations, while taxonomic filtering and associated annotations allow retrieved neighbourhoods to be examined in a comparative context. Functional information provides an additional dimension for interpreting these relationships, complementing embedding-based annotation approaches such as FANTASIA and the FANTASIA suite (Martínez-Redondo et al. 2025; Pérez-Canales et al. 2026). Such integration could help investigate whether homologous proteins retain comparable molecular neighbourhoods across distant lineages, how embedding relationships change following gene duplication, or whether proteins from different evolutionary backgrounds converge towards similar molecular properties. Previous studies have shown that protein language model representations can retain phylogenetic information, although this correspondence depends on the models and protein families considered (Hie et al. 2022; Tule et al. 2025; Fernández et al. 2026). NEBULA provides an infrastructure for exploring these questions across a broader taxonomic representation, but their evolutionary interpretation will require independent orthology assignments, phylogenetic frameworks and appropriate comparative models. Likewise, predicted functional annotations derived from embedding similarity should not be considered independent evidence of functional equivalence. The broader utility of NEBULA is therefore to facilitate hypothesis generation and comparative exploration while allowing researchers to integrate embedding-based observations with established evolutionary analyses.

The implementation and interpretation of NEBULA nevertheless involve several limitations. The current reference database relies on ProtT5 and mean-pooled whole-protein embeddings, which provide a practical representation for large-scale retrieval but may obscure domain-specific similarities, reduce resolution among closely related paralogues or emphasize sequence properties unrelated to the evolutionary relationships of interest. Alternative protein language models and residue-level representations may capture different aspects of protein similarity (Rives et al. 2021; Elnaggar et al. 2022; Kaminski et al. 2023; Pantolini et al. 2024; Tule et al. 2025). Recent benchmarking has also highlighted the influence of embedding anisotropy on similarity-based retrieval, emphasizing the importance of understanding representation geometry and developing appropriate statistical calibration (Bouras and Edwards 2026). In addition, the present benchmarks are based predominantly on human queries against a metazoan reference database, and their performance cannot necessarily be extrapolated to all protein families or to the complete phylogenetic diversity represented in NEBULA. Reference database composition and taxonomic sampling may also influence the interpretation of molecular neighbourhoods. From a computational perspective, exact nearest-neighbour searches using FAISS are efficient once indexes are loaded into memory (Johnson et al. 2021), but generating embeddings for new queries and loading large reference indexes introduce substantial overhead. DIAMOND therefore remains faster for some complete search workflows, and the storage and memory requirements of a database of this size may limit local deployment. More compact representations, alternative indexing strategies and persistent search services could help improve accessibility as biodiversity genomics initiatives continue to expand the available protein repertoire. These developments will also create opportunities to evaluate additional protein language models and investigate how the choice of representation influences the molecular relationships recovered.

NEBULA provides a resource for exploring protein diversity through a representation complementary to conventional sequence alignments. Its principal contribution is not to establish a new classification of evolutionary relationships, but to make large-scale protein embedding space searchable and interpretable through the integration of molecular similarities, taxonomic information and functional annotations. By enabling systematic investigation of protein neighbourhoods across the eukaryotic tree of life, NEBULA offers a practical foundation for exploring poorly characterized proteins, identifying candidate molecular relationships and developing new comparative approaches to protein evolution. Ultimately, its value will depend on how these embedding-based observations are combined with independent evolutionary and functional evidence to understand the diversification of proteins across lineages.

### Data and code availability

Code: The code of NEBULA is open source under the MIT licence at https://github.com/ MetazoaPhylogenomicsLab/NEBULA (*note: a release tag will be created and archived with a DOI on publication.*)

Database: The reference database v1, that is, the faiss indexes and metadata files of the 6 datasets (metazoa, viridiplantae, fungi, protista and archaea, totalling ∼560 GB) are available in Hugging Face Hub at https://huggingface.co/datasets/MetazomicsLab/Nebula_reference.

Analysis scripts: All scripts used to produce the numbers and figures of this paper, with the verification outputs, are available in https://github.com/MetazoaPhylogenomicsLab/Carbonetto_et_al_2026_NEBULA

## Acknowledgements

The authors acknowledge support from the OSCARS project, funded by the European Commission’s Horizon Europe Research and Innovation programme (grant agreement no. 101129751), the European Research Council (grant agreement no. 948281 to RF), the Agencia Estatal de Investigación (PID2024-162736OB-I00 to AMR, PID2024-161173NB-I00 funded by MICIU/AEI/10.13039/501100011033 and ERDF, EU to RF), and Anthropic AI for Science Program. The authors declare the usage of AI tools, as follows: ChatGPT was used to improve text clarity and grammar; Claude was used to generate figures 1 and 4G and the graphical abstract, as well as for support in code auditing and the generation of the github repository. All AI-generated content was checked by the authors.

## Supplementary figures

**Supplementary Figure 1.**
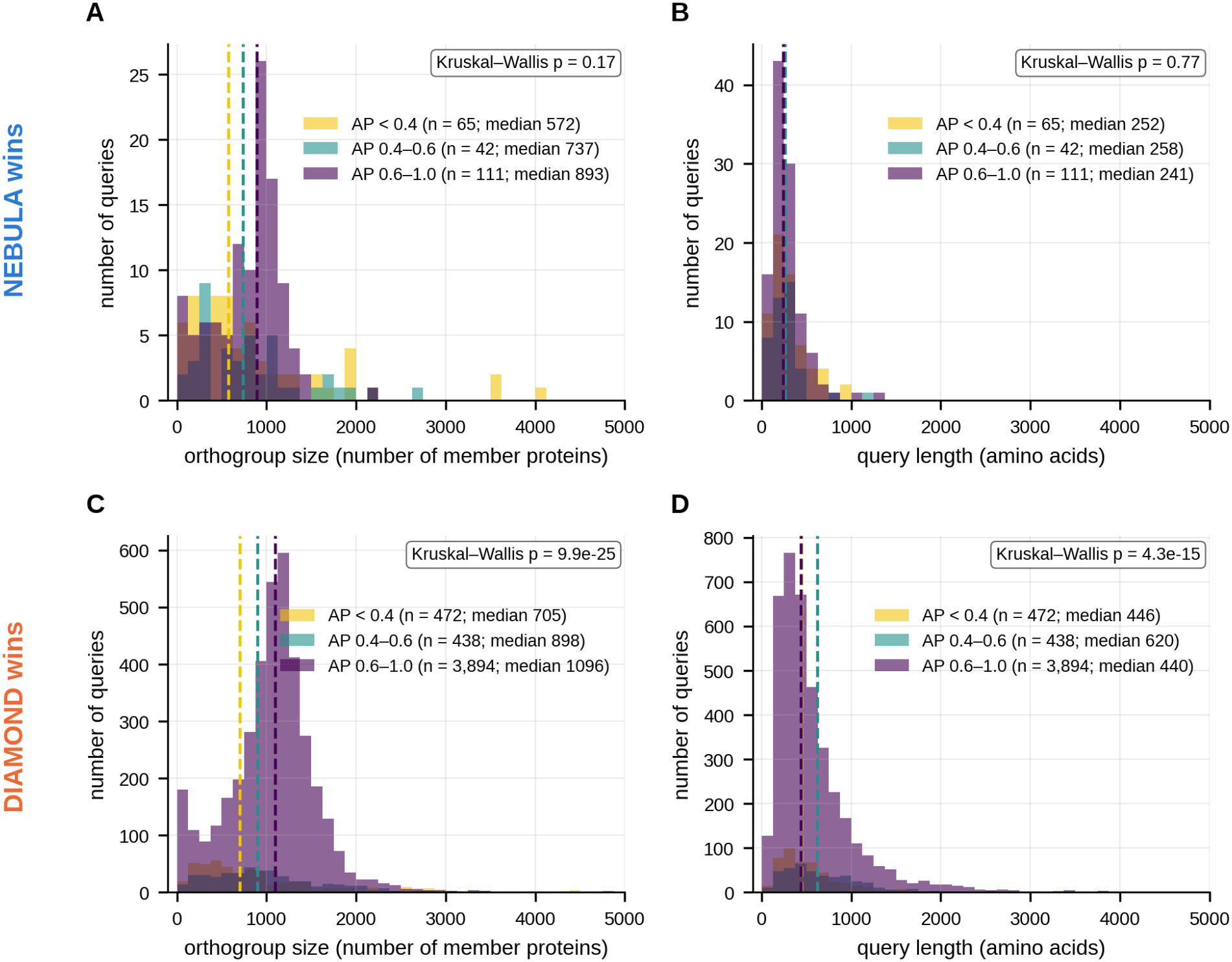
Orthogroup size and query protein length across average precision (AP) classes for NEBULA and DIAMOND. Queries for which NEBULA (upper panels; n = 218) or DIAMOND (lower panels; n = 4,804) achieved higher AP were divided into three performance classes: AP < 0.4 (yellow), 0.4–0.6 (teal) and 0.6–1.0 (purple). Histograms show the distributions of orthogroup size (A, C; number of member proteins) and query length (B, D; amino acids) across AP classes, with dashed vertical lines indicating the corresponding medians. Among NEBULA-winning queries, neither orthogroup size nor query length differed significantly across AP classes (Kruskal–Wallis tests, p = 0.17 and p = 0.77, respectively). Median orthogroup sizes were 572, 737 and 893 proteins, and median query lengths were 252, 258 and 241 amino acids, respectively, for the three AP classes in increasing order. In contrast, both variables differed significantly across AP classes among DIAMOND-winning queries (p = 9.9 × 10⁻²⁵ and p = 4.3 × 10⁻¹⁵, respectively), with median orthogroup sizes of 705, 898 and 1,096 proteins and median query lengths of 446, 620 and 440 amino acids.

**Supplementary Figure 2.**
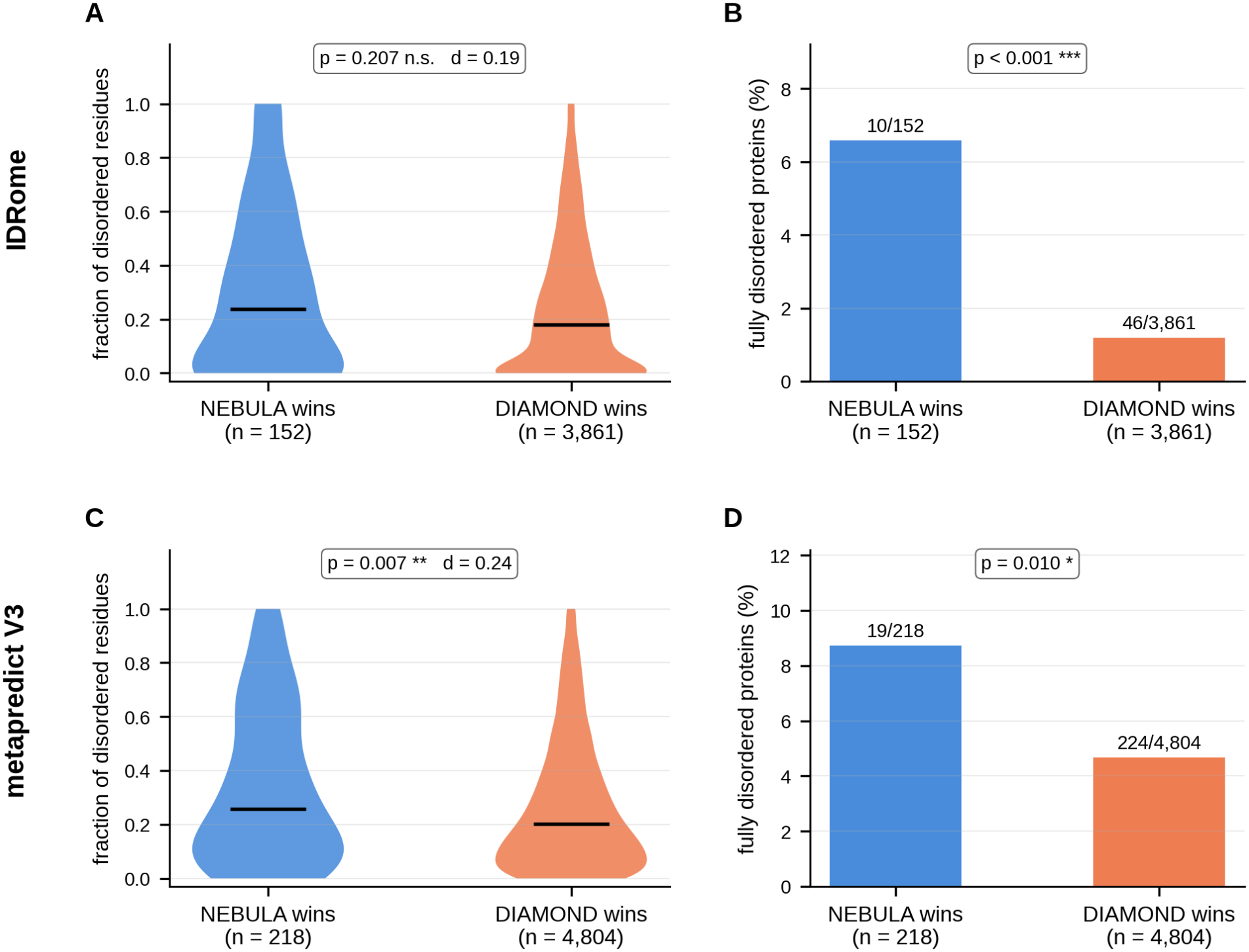
Intrinsic disorder of protein queries for which NEBULA or DIAMOND achieved higher retrieval accuracy in the orthogroup benchmark. Intrinsic disorder was assessed using two complementary approaches: (A, B) IDRome, for 4,013 human queries with available annotations (152 NEBULA wins and 3,861 DIAMOND wins), and (C, D) metapredict V3, for 5,022 queries (218 NEBULA wins and 4,804 DIAMOND wins; six ties excluded). Queries were assigned to the method achieving the higher average precision (AP). (A, C) Distributions of the fraction of disordered residues per query, with horizontal lines indicating medians. For IDRome, the disordered fraction was calculated as the combined length of annotated intrinsically disordered regions (IDRs) divided by protein length, assigning a value of zero to proteins without an IDR annotation. Differences between groups were assessed using two-sided Mann–Whitney tests, with *p*-values and effect sizes (Cohen’s *d*) indicated in the plots. (B, D) Proportion of fully disordered proteins among queries won by each method, with the number of fully disordered proteins and total queries indicated above each bar. Fully disordered proteins were defined as those containing an IDR spanning the entire sequence in IDRome, or having more than 80% of residues with a predicted disorder score above 0.5 in metapredict V3. Differences in proportions were assessed using chi-square tests.

**Supplementary Figure 3.**
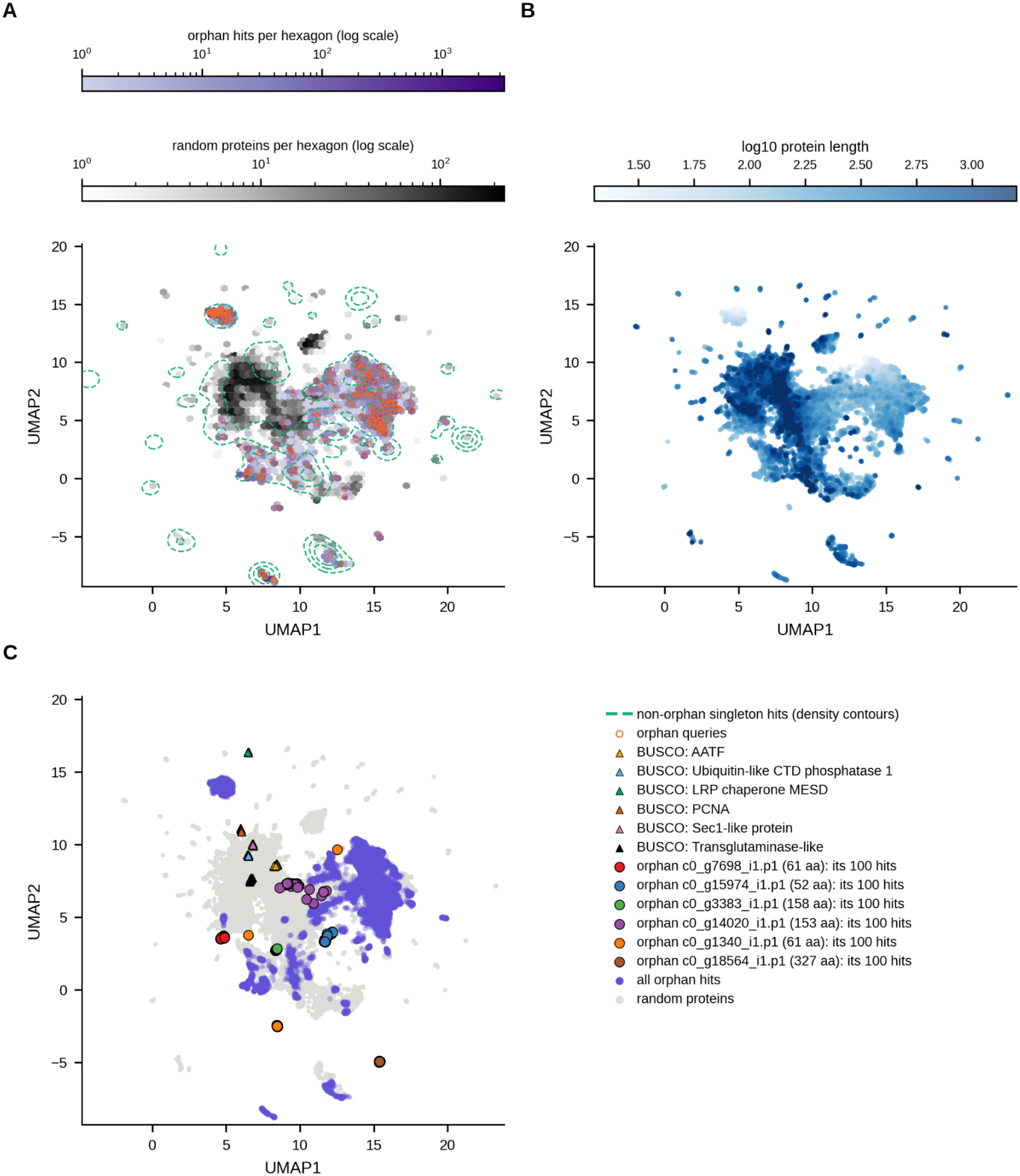
UMAP of the embeddings of the human putative orphans, their hits and random reference proteins. The embeddings of the orphan and non-orphan singleton queries, of their 100 nearest hits, of 20,000 random proteins of the metazoa database and of the 100 nearest hits of six BUSCO genes were reduced to 50 dimensions with PCA and projected jointly with UMAP (cosine metric). (A) Density of the projected proteins. Grey hexagons show the random retrieved proteins, and purple hexagons the hits of the 257 putative orphans, each protein weighted by the number of orphan queries for which it is a hit. Open orange circles represent the orphan queries. Green dashed lines show density contours (8%, 25% and 50% of the maximum) of the hits of the non-orphan human singleton queries, weighted by the number of queries. The scaled colour bars represent the number of proteins or hits per hexagon (logarithmic scale). (B) Random proteins and orphan hits, coloured by protein length (log10 scale). (C) Random proteins (grey) and orphan hits (purple). The 100 nearest hits of each of six BUSCO genes (triangles) and of six orphans queries (circles) are coloured. The six orphans were drawn at random from those with a compact hit group separated from the main orphan region. Groups were identified by density clustering of the projected hits (DBSCAN with eps = 0.5 and at least 20 proteins). A group was kept when a single orphan had at least 85 of its 100 hits in it. Groups were at least 2.5 UMAP units apart.

**Supplementary Figure 4.**
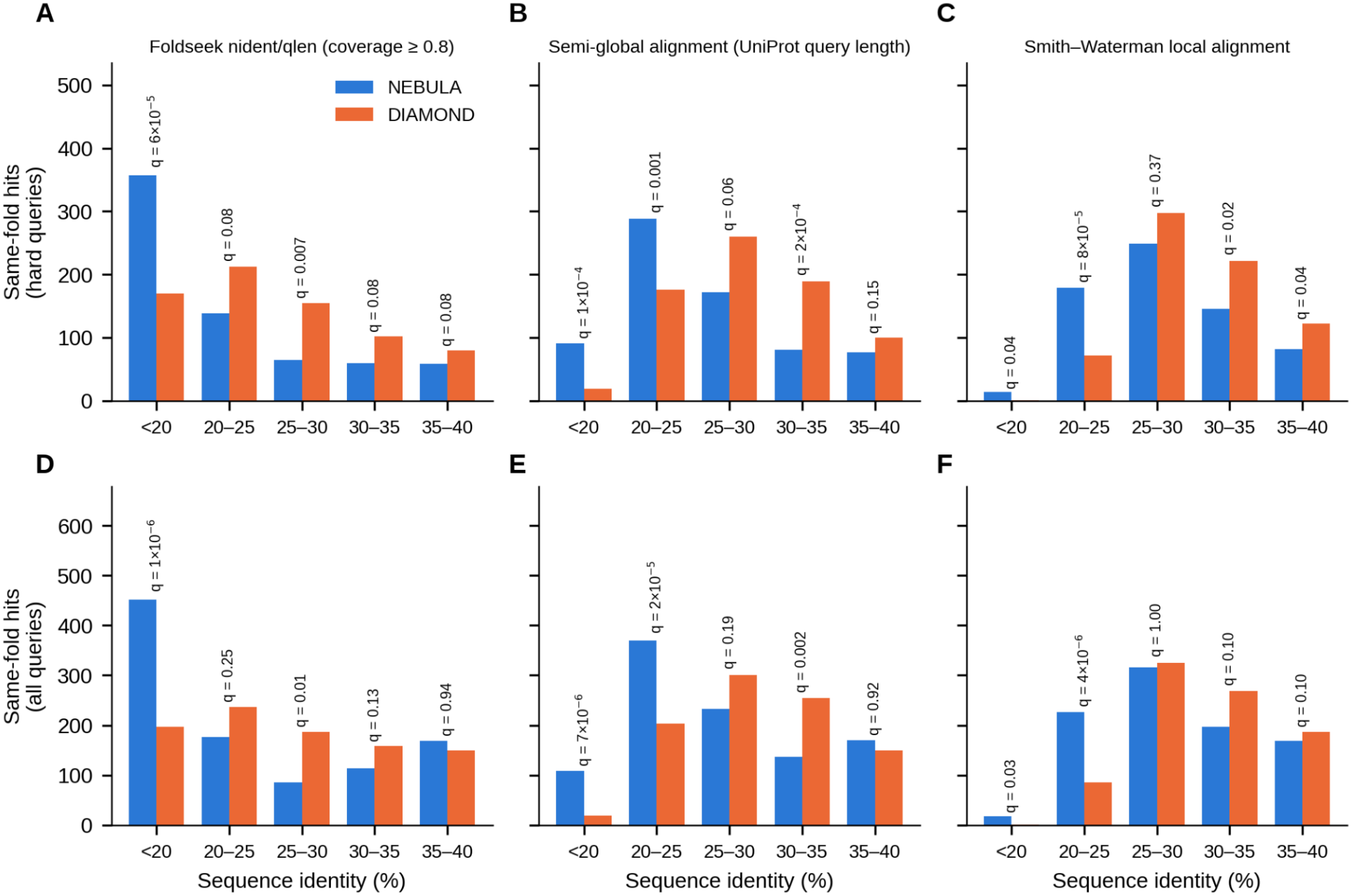
Identity intervals under three identity measures. Same-fold hits (qTM ≥ 0.5) per interval of sequence identity for NEBULA (blue) and DIAMOND (orange). Top row (A–C): the 70 *hard queries* (best DIAMOND hit below 50% identity, or no DIAMOND hit; 22 queries had no hit). Bottom row (D–F): all 100 queries. Identity was calculated three ways: (A, D) Foldseek ‘nident/qlen’ from the structural alignment (query coverage ≥ 0.8); (B, E) semi-global sequence alignment with free end gaps on the hit (parasail, BLOSUM62, gap opening 11, extension 1), identical residues divided by the length of the UniProt query sequence; (C, F) Smith–Waterman local alignment (same scoring), identical residues divided by the aligned length. Counts are summed over the queries of each set. To compare the two methods at the same list length, the NEBULA list of each query was truncated to the number of hits that DIAMOND returned for that query (DIAMOND top-30 list, E ≤ 1). Values above the bars are Benjamini–Hochberg q-values of two-sided Wilcoxon signed-rank tests on the per-query counts.

## Supplementary tables

**Supplementary Table 1.** List of species included in NEBULA.

**Supplementary Table 2.** Recall and precision (%) of NEBULA and DIAMOND (E ≤ 1e-3) for six example BUSCO genes ordered from the highest to the lowest AP value for NEBULA. ᵃ DIAMOND’s list ended earlier than NEBULA’s (E ≤ 1e-3); the values are for its complete list.

| Gene<br>(BUSCO group) | R | *k* | NEBULA recall | NEBULA precision | DIAMOND recall | DIAMOND precision |
|---|---|---|---|---|---|---|
| PCNA (504731) | 1,214 | 100 | 8.2 | 100.0 | 8.2 | 100.0 |
|  |  | 250 | 20.5 | 99.6 | 20.3 | 98.8 |
|  |  | 500 | 40.8 | 99.0 | 40.7 | 98.8 |
|  |  | 1,000 | 81.4 | 98.8 | 81.1 | 98.4 |
|  |  | 1,500 | 94.4 | 76.4 | 99.1<sup>a</sup> | 95.4<sup>a</sup> |
| LRP chaperone MESD (633007) | 924 | 100 | 10.7 | 99.0 | 10.5 | 97.0 |
|  |  | 250 | 26.5 | 98.0 | 26.2 | 96.8 |
|  |  | 500 | 53.0 | 98.0 | 52.8 | 97.6 |
|  |  | 1,000 | 87.3 | 80.7 | 98.6<sup>a</sup> | 97.0<sup>a</sup> |
|  |  | 1,500 | 89.0 | 54.8 | 98.6<sup>a</sup> | 97.0<sup>a</sup> |
| Ubiquitin-like CTD phosphatase 1 (526673) | 942 | 100 | 10.6 | 100.0 | 10.6 | 100.0 |
|  |  | 250 | 26.2 | 98.8 | 26.1 | 98.4 |
|  |  | 500 | 52.1 | 98.2 | 52.2 | 98.4 |
|  |  | 1,000 | 76.3 | 71.9 | 95.3<sup>a</sup> | 90.2<sup>a</sup> |
|  |  | 1,500 | 78.5 | 49.3 | 95.3<sup>a</sup> | 90.2<sup>a</sup> |
| Transglutaminase-like (522988) | 1,054 | 100 | 9.4 | 99.0 | 9.3 | 98.0 |
|  |  | 250 | 23.1 | 97.2 | 23.0 | 96.8 |
|  |  | 500 | 46.5 | 98.0 | 46.0 | 97.0 |
|  |  | 1,000 | 61.3 | 64.6 | 88.8 | 93.6 |
|  |  | 1,500 | 63.6 | 44.7 | 98.1<sup>a</sup> | 70.8<sup>a</sup> |
| AATF (428754) | 1,035 | 100 | 7.8 | 81.0 | 9.7 | 100.0 |
|  |  | 250 | 16.5 | 68.4 | 23.9 | 98.8 |
|  |  | 500 | 30.0 | 62.2 | 47.6 | 98.6 |
|  |  | 1,000 | 48.4 | 50.1 | 93.1 | 96.4 |
|  |  | 1,500 | 57.6 | 39.7 | 94.9<sup>a</sup> | 95.4<sup>a</sup> |
| Sec1-like protein (311758) | 1,263 | 100 | 6.8 | 86.0 | 7.8 | 99.0 |
|  |  | 250 | 11.5 | 58.0 | 19.1 | 96.4 |
|  |  | 500 | 15.6 | 39.4 | 38.7 | 97.8 |
|  |  | 1,000 | 21.1 | 26.7 | 77.6 | 98.0 |
|  |  | 1,500 | 29.2 | 24.6 | 89.5 | 75.3 |

## Notes

https://github.com/MetazoaPhylogenomicsLab/NEBULA

https://huggingface.co/datasets/MetazomicsLab/Nebula_reference

https://github.com/MetazoaPhylogenomicsLab/Carbonetto_et_al_2026_NEBULA

### Competing Interest Statement

The authors have declared no competing interest.

## References

1. Altschul SF, Gish W, Miller W, Myers EW, Lipman DJ. 1990. Basic local alignment search tool. J Mol Biol. 215:403–410. 10.1016/S0022-2836(05)80360-2

2. Berman HM, Westbrook J, Feng Z, Gilliland G, Bhat TN, Weissig H, Shindyalov IN, Bourne PE. 2000. The Protein Data Bank. Nucleic Acids Res. 28:235–242. 10.1093/nar/28.1.235

3. Bouras G, Edwards RA. 2026. Know thy neighbour: benchmarking protein language model embedding-based annotation reveals anisotropy substantially impacts retrieval. *bioRxiv*. 10.64898/2026.11.13.766344

4. Buchfink B, Reuter K, Drost HG. 2021. Sensitive protein alignments at tree-of-life scale using DIAMOND. Nat Methods. 18:366–368. 10.1038/s41592-021-01101-x

5. Burley SK, Bhatt R, Bhikadiya C, Bi C, Biester A, Biswas P, Bittrich S, Blaumann S, Brown R, Chao H, et al. 2025. Updated resources for exploring experimentally-determined PDB structures and computed structure models at the RCSB Protein Data Bank. Nucleic Acids Res. 53:D564– D574. 10.1093/nar/gkae1091

6. Dallago C, Schütze K, Heinzinger M, Olenyi T, Littmann M, Lu AX, Yang KK, Min S, Yoon S, Morton JT, et al. 2021. Learned embeddings from deep learning to visualize and predict protein sets. Curr Protoc. 1:e113. 10.1002/cpz1.113

7. Dana JM, Gutmanas A, Tyagi N, Qi G, O’Donovan C, Martin M, Velankar S. 2019. SIFTS: updated Structure Integration with Function, Taxonomy and Sequences resource allows 40-fold increase in coverage of structure-based annotations for proteins. Nucleic Acids Res. 47:D482–D489. 10.1093/nar/gky1114

8. Danwada S, Udomprasert P, Raychawdhary N, Seals CD, Wu L, Bhattacharya S. 2026. Evaluating protein language model embeddings for structural similarity in the protein-sequence twilight zone. bioRxiv. 10.64898/2026.07.31.742099

9. Daily J. 2016. Parasail: SIMD C library for global, semi-global, and local pairwise sequence alignments. BMC Bioinformatics. 17:81. 10.1186/s12859-016-0930-z

10. Elnaggar A, Heinzinger M, Dallago C, Rehawi G, Wang Y, Jones L, Gibbs T, Feher T, Angerer C, Steinegger M, et al. 2022. ProtTrans: toward understanding the language of life through self-supervised learning. IEEE Trans Pattern Anal Mach Intell. 44:7112–7127. 10.1109/TPAMI.2021.3095381

11. Feng Y, Ding J, Lin Y, Cui D, Li K, Zheng D, Cai Z, Bell SD, Wu F. 2025. Serial innovations by Asgard archaea shaped the DNA replication machinery of the early eukaryotic ancestor. Nat Ecol Evol. 9:2333–2345. 10.1038/s41559-025-02882-6

12. Fernández R, Valverde S, Bombarely A, Cases I, Handley SA, Rojas AM. 2026. Rethinking molecular evolution through protein language model embeddings. Trends Genet. 10.1016/j.tig.2026.05.014

13. Fu L, Niu B, Zhu Z, Wu S, Li W. 2012. CD-HIT: accelerated for clustering the next-generation sequencing data. Bioinformatics. 28:3150–3152. 10.1093/bioinformatics/bts565

14. Heinzinger M, Littmann M, Sillitoe I, Bordin N, Orengo C, Rost B. 2022. Contrastive learning on protein embeddings enlightens midnight zone. NAR Genom Bioinform. 4:lqac043. 10.1093/nargab/lqac043

15. Hie BL, Yang KK, Kim PS. 2022. Evolutionary velocity with protein language models predicts evolutionary dynamics of diverse proteins. Cell Syst. 13:274–285.e6. 10.1016/j.cels.2022.01.003

16. Johnson J, Douze M, Jégou H. 2021. Billion-scale similarity search with GPUs. IEEE Trans Big Data. 7:535–547. 10.1109/TBDATA.2019.2921572

17. Kaminski K, Ludwiczak J, Pawlicki K, Alva V, Dunin-Horkawicz S. 2023. pLM-BLAST: distant homology detection based on direct comparison of sequence representations from protein language models. Bioinformatics. 39:btad579. 10.1093/bioinformatics/btad579

18. Lewin HA, Robinson GE, Kress WJ, Baker WJ, Coddington J, Crandall KA, Durbin R, Edwards SV, Forest F, Gilbert MTP, et al. 2018. Earth BioGenome Project: sequencing life for the future of life. Proc Natl Acad Sci U S A. 115:4325–4333. 10.1073/pnas.1720115115

19. Lin Z, Akin H, Rao R, Hie B, Zhu Z, Lu W, Smetanin N, Verkuil R, Kabeli O, Shmueli Y, et al. 2023. Evolutionary-scale prediction of atomic-level protein structure with a language model. Science. 379:1123–1130. 10.1126/science.ade2574

20. Liu W, Wang Z, You R, Xie C, Wei H, Xiong Y, Yang J, Zhu S. 2024. PLMSearch: protein language model powers accurate and fast sequence search for remote homology. Nat Commun. 15:2775. 10.1038/s41467-024-46808-5

21. Lotthammer JM, Hernández-García J, Griffith D, Weijers D, Holehouse AS, Emenecker RJ. 2024. Metapredict enables accurate disorder prediction across the tree of life. bioRxiv. 10.1101/2024.11.05.622168

22. Manni M, Berkeley MR, Seppey M, Simão FA, Zdobnov EM. 2021. BUSCO update: novel and streamlined workflows along with broader and deeper phylogenetic coverage for scoring of eukaryotic, prokaryotic, and viral genomes. Mol Biol Evol. 38:4647–4654. 10.1093/molbev/msab199

23. Martínez-Redondo GI, Vargas-Chávez C, Eleftheriadi K, Benítez-Álvarez L, Vázquez-Valls M, Fernández R. 2024. MATEdb2, a collection of high-quality metazoan proteomes across the animal tree of life to speed up phylogenomic studies. Genome Biol Evol. 16:evae235. 10.1093/gbe/evae235

24. Martínez-Redondo GI, Pérez-Canales FM, Carbonetto B, Fernández JM, Barrios-Núñez I, Vázquez-Valls M, Cases I, Rojas AM, Fernández R. 2025. FANTASIA leverages language models to decode the functional dark proteome across the animal tree of life. Commun Biol. 8:1227. 10.1038/s42003-025-08651-2

25. Martínez-Redondo GI, Eleftheriadi K, Salces-Ortiz J, Escudero N, Fernández-Álvarez FÁ, Carbonetto B, Vargas-Chávez C, García-Vernet R, Palma-Guerrero J, Rentería L, et al. 2026. Convergent genomic trajectories shape adaptation to life on land across animal lineages. Nat Commun. 17:8782. 10.1038/s41467-026-75551-2

26. Olson D, Colligan T, Demekas D, Roddy JW, Youens-Clark K, Wheeler TJ. 2025. NEAR: neural embeddings for amino acid relationships. Bioinformatics. 41:i449–i457. 10.1093/bioinformatics/btaf198

27. Pantolini L, Studer G, Pereira J, Durairaj J, Tauriello G, Schwede T. 2024. Embedding-based alignment: combining protein language models with dynamic programming alignment to detect structural similarities in the twilight-zone. Bioinformatics. 40:btad786. 10.1093/bioinformatics/btad786

28. Pérez-Canales FM, Domínguez-Rodríguez À, Carbonetto B, Fernández R, Cases I, Rojas AM. 2026. FANTASIA suite: a reproducible and configurable framework for embedding-based functional annotation of proteins. NAR Genom Bioinform. 8:lqag106. 10.1093/nargab/lqag106

29. Pertea G, Pertea M. 2020. GFF utilities: GffRead and GffCompare. F1000Res. 9:304. 10.12688/f1000research.23297.2

30. Richter DJ, Berney C, Strassert JFH, Poh YP, Herman EK, Muñoz-Gómez SA, Wideman JG, Burki F, de Vargas C. 2022. EukProt: a database of genome-scale predicted proteins across the diversity of eukaryotes. Peer Community J. 2:e56. 10.24072/pcjournal.173

31. Rives A, Meier J, Sercu T, Goyal S, Lin Z, Liu J, Guo D, Ott M, Zitnick CL, Ma J, et al. 2021. Biological structure and function emerge from scaling unsupervised learning to 250 million protein sequences. Proc Natl Acad Sci U S A. 118:e2016239118. 10.1073/pnas.2016239118

32. Rost B. 1999. Twilight zone of protein sequence alignments. Protein Eng. 12:85–94. 10.1093/protein/12.2.85

33. Tautz D, Domazet-Lošo T. 2011. The evolutionary origin of orphan genes. Nat Rev Genet. 12:692–702. 10.1038/nrg3053

34. Tesei G, Lindorff-Larsen K. 2023. Improved predictions of phase behaviour of intrinsically disordered proteins by tuning the interaction range. Open Res Eur. 2:94. 10.12688/openreseurope.14967.2

35. Tesei G, Trolle AI, Jonsson N, Betz J, Knudsen FE, Pesce F, Johansson KE, Lindorff-Larsen K. 2024. Conformational ensembles of the human intrinsically disordered proteome. Nature. 626:897–904. 10.1038/s41586-023-07004-5

36. The UniProt Consortium. 2025. UniProt: the Universal Protein Knowledgebase in 2025. Nucleic Acids Res. 53: D609–D617. 10.1093/nar/gkae1010

37. Tule S, Foley G, Bodén M. 2025. Do protein language models learn phylogeny? Brief Bioinform. 26:bbaf047. 10.1093/bib/bbaf047

38. van Kempen M, Kim SS, Tumescheit C, Mirdita M, Lee J, Gilchrist CLM, Söding J, Steinegger M. 2024. Fast and accurate protein structure search with Foldseek. Nat Biotechnol. 42:243–246. 10.1038/s41587-023-01773-0

39. Wang G, Dunbrack RL. 2003. PISCES: a protein sequence culling server. Bioinformatics. 19:1589–1591. 10.1093/bioinformatics/btg224

40. Wang Z, Chen H, Jin S, Li Z, Mei Y, Xiao Y, Zhao C, Zhou T, Li F, Liu Y, et al. 2026. InsectBase 3.0: a comprehensive multi-omics resource for insects. Nucleic Acids Res. 54:D1143–D1151. 10.1093/nar/gkaf1248

41. Wright PE, Dyson HJ. 2015. Intrinsically disordered proteins in cellular signalling and regulation. Nat Rev Mol Cell Biol. 16:18–29. 10.1038/nrm3920

42. Wu C, Zhang H, Chen L. 2026. Evaluation of protein sequence retrieval via protein language model embeddings and FAISS. Comput Biol Chem. Published online September 25, 2026. 10.1016/j.compbiolchem.2026.109411

43. Xu J, Zhang Y. 2010. How significant is a protein structure similarity with TM-score = 0.5? Bioinformatics. 26:889–895. 10.1093/bioinformatics/btq066

44. Zarin T, Strome B, Nguyen Ba AN, Alberti S, Forman-Kay JD, Moses AM. 2019. Proteome-wide signatures of function in highly diverged intrinsically disordered regions. eLife. 8:e46883. 10.7554/eLife.46883

45. Zhang Y, Skolnick J. 2004. Scoring function for automated assessment of protein structure template quality. Proteins. 57:702–710. 10.1002/prot.20264

